# A non-canonical role for the BH3-only protein BIK in human neuronal differentiation and morphogenesis

**DOI:** 10.64898/2026.12.10.773125

**Authors:** Selena E. Romero, Richa Basundra, Deniz Kesmen, Austin Hepperla, Maria Clara Zanellati, Adriana S. Beltran, Sarah Cohen, Mohanish Deshmukh

## Abstract

Apoptotic proteins are increasingly recognized to serve critical functions beyond programmed cell death, yet the non-canonical roles of BH3-only proteins during neuronal development remain largely unknown. This is particularly interesting in neurons as they are remarkably resistant to apoptosis while simultaneously expressing several pro-apoptotic BH3-only proteins. Here, we identified the pro-apoptotic BH3-only protein BIK as paradoxically increased in neuronal differentiation, suggesting a function independent of cell death. Using CRISPR-Cas9, we generated human embryonic stem cells with heterozygous or homozygous deletion of BIK, and found that BIK deficiency did not alter pluripotency, chromosomal integrity, or sensitivity to apoptosis. Differentiation of these cells into neurons using an NGN2-induction model revealed that BIK-deficient neurons had significantly reduced neuronal complexity, with fewer Sholl intersections and multiple measures of neurite branching. BIK-deficient neurons also exhibited altered Golgi morphology, consistent with an immature state. Transcriptomic analyses revealed premature downregulation of cell cycle genes and failure to engage neuronal specification and maturation programs, including a significant reduction of the neuronal specification marker BRN2. Notably, these results were observed in both heterozygous and homozygous BIK-deficient neurons, suggesting that BIK is important for optimal neuronal differentiation, as even partial loss is sufficient to disrupt these programs. Together, these findings demonstrate a non-canonical role for BIK in coordinating neuronal differentiation and morphogenesis, and expand our understanding of BCL-2 family proteins beyond their established roles in cell death.

## Introduction

The threshold for the engagement of apoptosis varies widely across different cell types, correlating with their specific physiological needs. Stem cells, for example, are highly sensitive to several apoptotic insults including DNA damage and rapidly die upon apoptotic stimulation ^1, 2, 3, 4, 5^. This rapid apoptotic response serves to protect the development of the organism, ensuring that those cells with mutated DNA do not proliferate. Conversely, mature neurons are remarkably resistant to many apoptotic insults, reflecting the ability of these post-mitotic cells to survive long-term ^6, 7, 8, 9, 10^. This transition from apoptotic hypersensitivity to resistance raises fundamental questions about how apoptotic thresholds are established and remodeled during neuronal differentiation.

Although the core apoptotic machinery is conserved across cell types, the expression of key BCL-2 family regulators is dynamically remodeled during neuronal differentiation ^6^. The pro-apoptotic proteins BAX and BAK both decrease with differentiation ^10, 11^, with BAK being completely silenced in neurons ^6, 12, 13, 14, 15^. On the anti-apoptotic side, BCL-xL and BCL-w are significantly increased with nervous system development and neuronal maturation ^16, 17, 18, 19, 20^. Together, these changes shift the balance of pro- and anti-apoptotic proteins to favor long-term neuronal survival.

The dynamic expression of apoptotic proteins during differentiation may not solely reflect changes in apoptotic sensitivity. Indeed, it is increasingly appreciated that apoptotic proteins serve critical functions independent of their roles in cell death ^21, 22, 23,24^. For example, MCL-1 is crucial for the maintenance of stem cell pluripotency and mitochondrial morphology ^25, 26^. Similarly, BAX and BAK are required for normal mitochondrial fission/fusion dynamics ^27, 28^, and several BCL-2 proteins play critical roles in cellular metabolism ^23, 29^ and calcium homeostasis ^23, 30, 31^. These non-canonical functions suggest that changes in BCL-2 family protein expression during neuronal differentiation may reflect roles beyond apoptotic regulation.

The BH3-only proteins are a pro-apoptotic subset of the BCL-2 family proteins whose expression dynamically changes with differentiation. In stem cells, several BH3-only proteins including NOXA are highly expressed ^1, 32^, contributing to rapid stem cell death^1^. As anticipated, many of the BH3-only proteins are completely silenced in postnatal mature neurons and require transcriptional induction upon apoptotic insult ^6, 33, 34, 35^. While select BH3-only proteins have been implicated in non-apoptotic processes, including the regulation of autophagy ^36, 37^ and mitochondrial dynamics ^26, 38^, the potential non-canonical functions of BH3-only proteins during neuronal differentiation remain largely unexplored.

Here, we report that the BH3-only protein BIK is paradoxically upregulated during neuronal differentiation. To investigate possible non-canonical roles for BIK, we generated BIK-deficient human embryonic stem cells (hESCs) and examined their differentiation. Deletion of BIK in stem cells did not affect stem cell pluripotency or apoptosis dynamics. However, transcriptomic analysis revealed premature downregulation of cell cycle genes concurrent with failure to engage neuronal maturation programs. Strikingly, neurite complexity and Golgi apparatus morphology were both altered with the loss or reduction of BIK. Together, these results identify an unexpected non-canonical role for BIK in optimal neuronal differentiation and demonstrate that BCL-2 family proteins can coordinate neurodevelopmental programs beyond their canonical apoptotic function.

## Results

### The pro-apoptotic BH3-only gene BIK is upregulated during neuronal differentiation

As neurons differentiate and become mature, they are known to employ multiple mechanisms which confer resistance to apoptotic insults ^6, 7, 8, 39, 40^. These include the downregulation of select pro-apoptotic genes (*e.g.* BAK, BH3-only proteins) ^6, 12, 13, 14^ and upregulation of anti-apoptotic BCL-2 family genes (*e.g.* BCL-xL, BCL-w) ^16, 17, 18, 19^. It has only recently been appreciated that apoptotic proteins perform functions unrelated to their roles in cell death ^21, 22, 23, 24, 41^. Thus, to identify cell death proteins with potential non-apoptotic functions, we examined the gene expression patterns of the BH3-only genes, a pro-apoptotic subset of the BCL-2 family, during neuronal differentiation.

Using H9 (WA09) human embryonic stem cells (hESCs), we generated cells with a doxycycline-inducible expression cassette of neurogenin2 (NGN2) *via* piggyBac transposon integration (H9-NGN2). Induced expression of NGN2 was then used to drive differentiation of these cells into a neuronal lineage ^42^ (NGN2-iN) (Figure 1A), where we then examined levels of BH3-only family members NOXA, BIM, BMF, and BIK genes during differentiation. Consistent with our previous findings ^1^, NOXA levels decreased precipitously with differentiation (Figure 1B). We similarly found the BH3-only genes BIM and BMF to be highly expressed in stem cells but decreased upon neuronal differentiation (Figure 1B). Paradoxically however, the pro-apoptotic BH3-only gene BIK displayed the opposite expression pattern and was most highly expressed in Day 30 neurons (NGN2-iN D30) (Figure 1B). This unexpected neuronal expression of BIK was not confined to hESC-derived neurons but was also observed during the NGN2-induced neuronal differentiation of KOLF induced pluripotent stem cells (iPSCs) (Supplemental Figure 1), and in a distinct model of nociceptive neuronal differentiation in H9 hESCs (Supplemental Figure 2). Together, these results suggest that BIK has a role during neuronal differentiation, independent of its canonical function in apoptosis.

**Figure 1:**
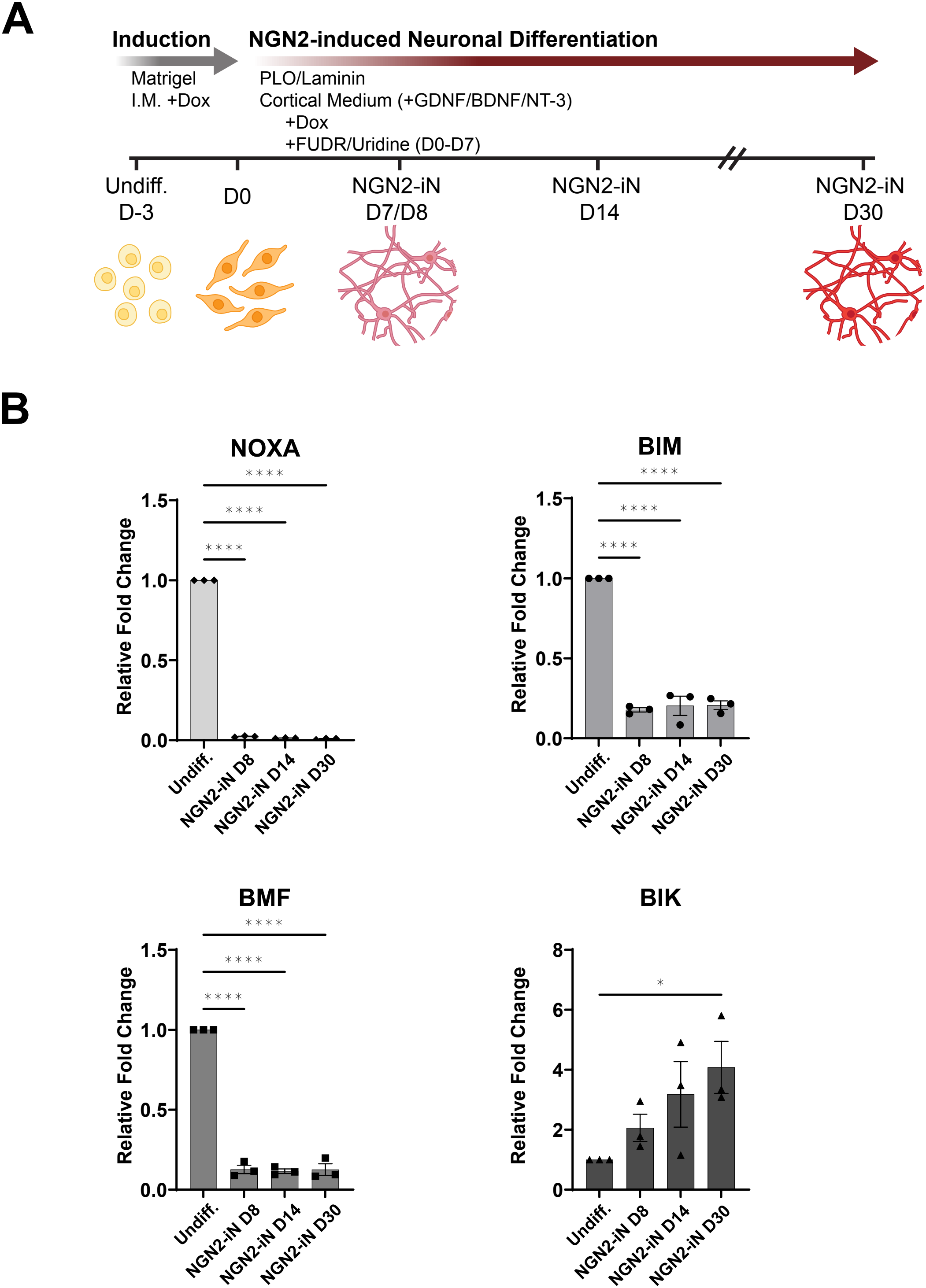
The pro-apoptotic BH3-only BIK is induced during neuronal differentiation. (A) Schematic of neurogenin2 (NGN2)-induced neuronal (NGN2-iN) differentiation protocol. Cells were collected at Day −3 (Undifferentiated hESCs), Day 0 (cultured in Induction medium, I.M., in the presence of doxycycline), and several days after addition of Cortical medium in the presence of Dox (NGN2-iN D7/D8, D14, D30). (B) RT-qPCR of pro-apoptotic BH3-only genes NOXA, BIM, BMF and BIK during NGN2-iN differentiation in WT H9s. Individual data points of N=3 biological replicates with error bars representing standard error of the mean. Fold change relative to Undiff (Day −3). Statistical differences were examined by one way ANOVA compared to Undiff. * P ≤ 0.05; **** P ≤ 0.0001

### BIK deficiency does not alter pluripotency, genome stability, or apoptotic response in undifferentiated hESCs

To examine the role of BIK during neuronal differentiation we utilized the CRISPR-Cas9 system to generate both BIK-heterozygous (BIK-Het) and BIK-homozygous knockout cells (BIK-KO) using the previously generated WT H9-NGN2 hESC cell line (Figure 2A). Amplification across the targeted region (Exon2 forward to Exon4 reverse) yielded the expected ∼4.8 kb product in WT control and CRISPR control cells and a ∼500 bp product in both BIK-Het and BIK-KO cells, consistent with excision (Figure 2B).

**Figure 2:**
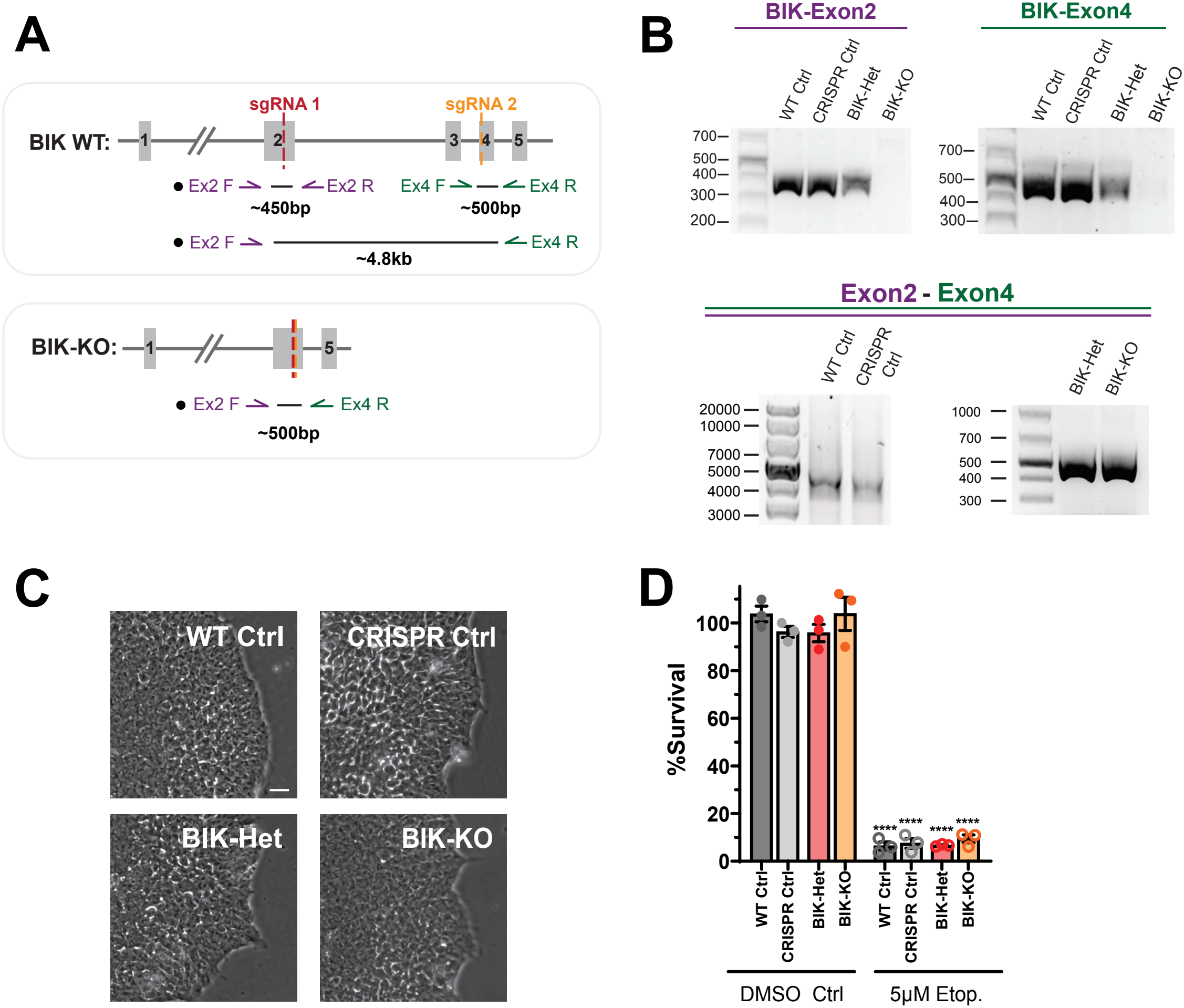
Generation of BIK heterozygous and homozygous knockout hESCs *via* CRISPR/Cas9. (A) Top: Schematic of CRISPR/Cas9 strategy to generate BIK-Het and BIK-KO hESCs, highlighting two short guide RNA (sgRNA) sites, and primers surrounding those cut sites. Expected amplicons generated by primer pairs in the WT BIK locus. Bottom: Schematic of expected product after CRISPR/Cas9 partial excision of Exon 2, full excision of Exon 3, and partial excision of Exon 4, and expected amplicon generated from Exon 2 Forward and Exon 4 reverse primers to validate excision. (B) DNA gels of amplicons generated from (Top) Exon2, Exon4, and (Bottom) Exon2-Exon4 primer pairs in WT control, CRISPR control, BIK-Het, and BIK-KO hESCs. (C) Phase images of WT control, CRISPR control, BIK-Het and BIK-KO hESC undifferentiated colonies. Scale bar = 50µm (D) Quantification of cell survival in undifferentiated stage after 5 hours of treatment with DMSO or 5µM etoposide. Individual data points of N=3 biological replicates with error bars representing standard error of the mean. Statistical differences were examined by one-way ANOVA with each cell line compared to its DMSO control. **** P ≤ 0.0001

Because the long and short products amplify with very different efficiencies, zygosity was not assigned from this reaction. Retention of one intact allele in BIK-Het cells was instead established by the individual assessment of Exon2 and Exon4 amplicons, present in BIK-Het but absent in BIK-KO cells (Figure 2B), and confirmed by sequencing of the Exon2–Exon4 amplicon, which recovered both wild-type and deleted alleles in BIK-Het and only the deleted allele in BIK-KO (Supplemental Figure 3).

Characterization of the undifferentiated cells (without doxycycline) showed no significant differences in stem cell colony morphology (Figure 2C). All cell lines also exhibited no differences in pluripotency *via* immunofluorescence for SSEA4, OCT4, NANOG, and SOX2 (Supplemental Figure 4A, B). Further, trilineage differentiation assays revealed no significant differences between controls and BIK-Het and BIK-KO (Supplemental Figures 5-8), and all cells displayed a typical XX karyotype with no chromosomal aberrations (Supplemental Figure 9). As BIK is a pro-apoptotic protein, we also tested whether the BIK-deficient hESCs had altered susceptibility to DNA damage. We found no differences between controls and the BIK-Het and BIK-KO stem cells in their ability to undergo apoptosis upon exposure to etoposide (Figure 2D, Supplemental Figure 10). Thus, BIK deficiency did not affect the pluripotent state, nor apoptotic capability, of the undifferentiated hESCs.

### BIK-deficient neurons display decreased neurite complexity

To investigate the contribution of BIK to neuronal differentiation, the NGN2-engineered cells were then differentiated into induced neurons (NGN2-iN) using the same protocol established for H9-NGN2 hESCs ^43^ (Figure 1A). Doxycycline treatment induced comparable NGN2 transcript expression across all genotypes as measured by RNA sequencing (RNA-seq) (Supplemental Figure 11). Additionally, the number of BIK-Het and BIK-KO neurons generated was not statistically different from the CRISPR control (Supplemental Figure 12), together indicating BIK deficiency does not affect the generation of neurons. Importantly however, sparse green fluorescent protein (GFP) labeling *via* transfection, and neurite tracing at day 14 (NGN2-iN D14) revealed that both the BIK-Het and the BIK-KO neurons were markedly less complex across multiple morphological measures as compared to the WT and CRISPR control neurons (Figure 3A). Specifically, we observed significantly fewer intersections in the BIK-deficient neurons *via* Sholl analysis ^44^ (Figure 3B), as well as fewer branch points, number of branches, and terminal branches (Figure 3C). Together, these results show that BIK is important for establishing neuronal complexity.

**Figure 3:**
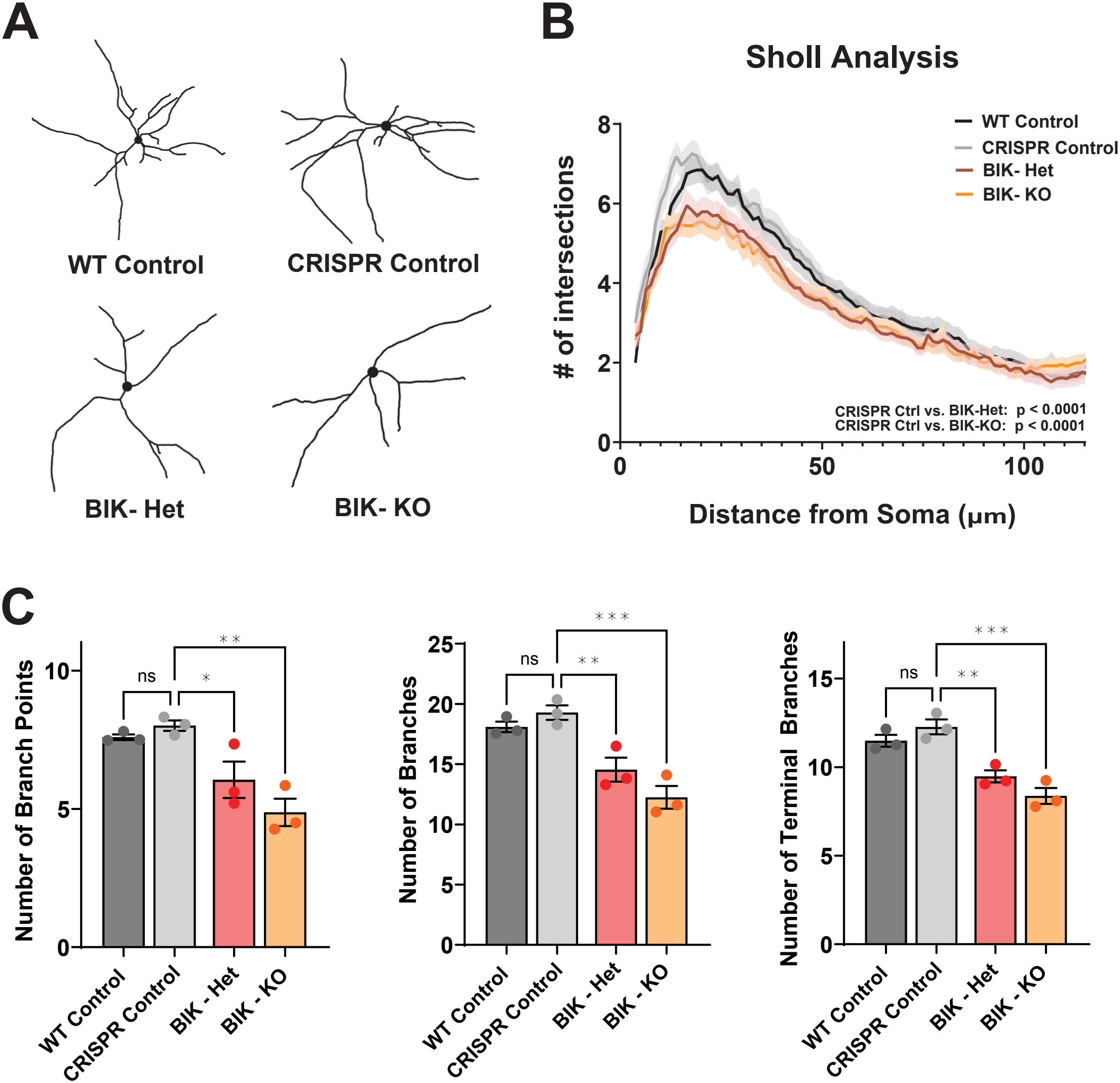
BIK-deficient neurons exhibit decreased neurite complexity. (A) Representative neuron traces of sparse labeled neurons from WT control, CRISPR control, BIK-Het, and BIK-KO neurons at Day 14 (NGN2-iN D14). (B) Sholl analysis of WT control, CRISPR control, BIK-Het, and BIK-KO NGN2-iN D14 neurons. Sholl calculated from 58-65 neurons traced from N=3 biological replicates. Statistics calculated with two-way ANOVA with Dunnett’s multiple comparisons test, comparing all genotypes to CRISPR control. (C) Quantification of number of branch points, number of branches, and number of terminal branches generated from 58-65 neuron traces described in (B). Individual data points of N=3 biological replicates with error bars representing standard error of the mean. Statistics calculated using One-way ANOVA with comparison to CRISPR control. * P ≤ 0.05; ** P ≤ 0.01; *** P ≤ 0.001

### BIK deficiency causes early downregulation of cell cycle and neuronal morphology pathways

To obtain mechanistic insight into the observed neuronal complexity defects, we probed for genes that were affected by a reduction or lack of BIK during neuronal differentiation. Using bulk RNA-seq of samples collected from undifferentiated stem cells (Undiff.), doxycycline induced cells (Ind.; +DOX but without neuronal medium), and neurons at day 14 (NGN2-iN D14) and day 30 (NGN2-iN D30), we identified genes that were differentially expressed in the BIK-Het and BIK-KO cells and compared to the CRISPR control cells in all of these four timepoints. Transcriptomic analysis identified 856 differentially expressed genes (DEGs) with altered expression in the BIK-KO cells as compared to the CRISPR controls (Figure 4A). We first examined when these genes are normally expressed during neuronal differentiation. Virtually none of these genes were expressed in the undifferentiated hES cells (Undiff: 48 DEGs) (Figure 4A). In contrast, the overwhelming majority (∼94%) of these genes exhibit marked changes in their expression during neuronal differentiation, a finding that is indicative of the importance of BIK in this process (Ind: 566 DEGs; NGN2-iN D14: 255 DEGs; NGN2-iN D30: 135 DEGs) (Figure 4A).

**Figure 4:**
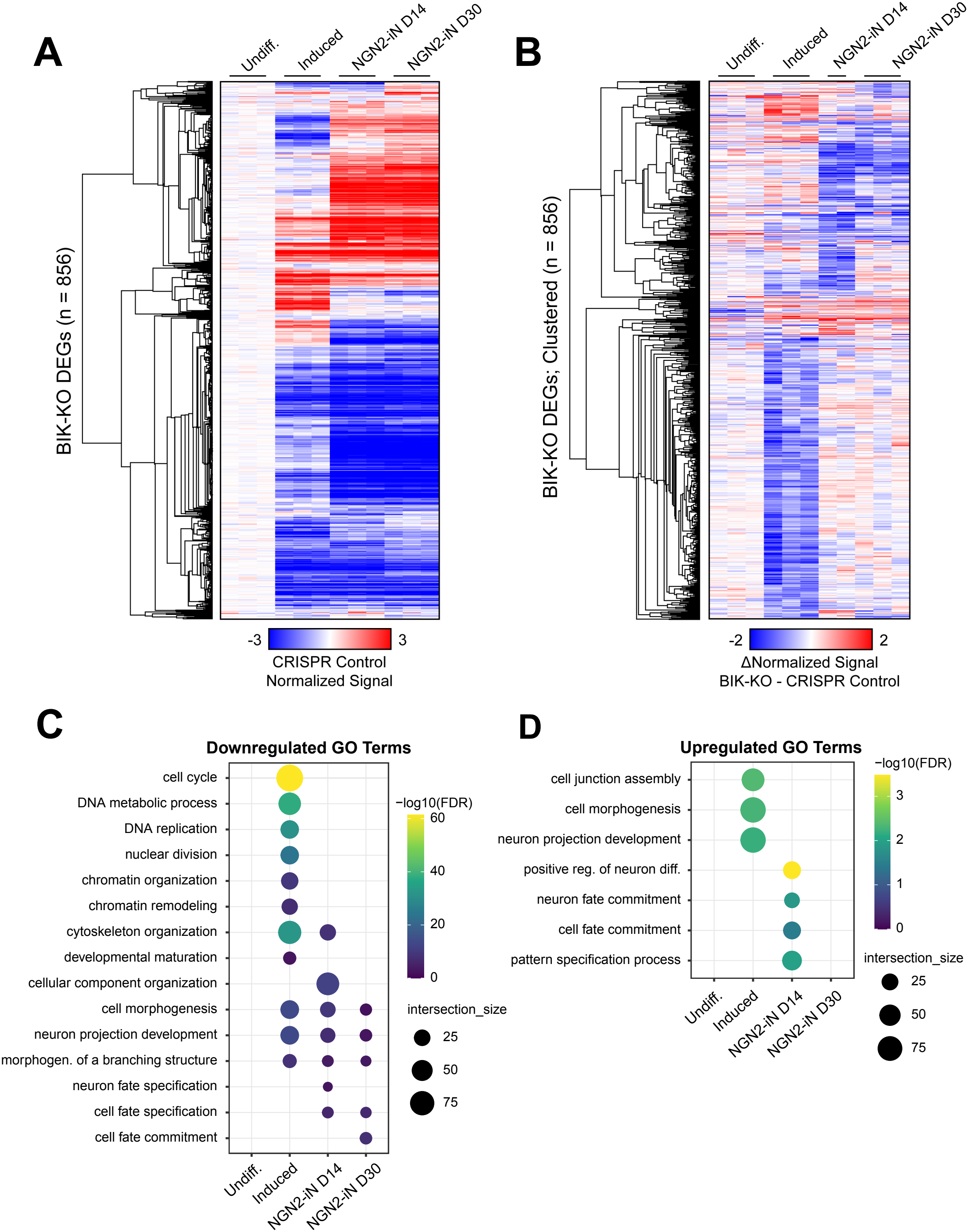
BIK-deficiency causes misregulation of key differentiation pathways. (A) Heatmap showing the normal expression pattern of the 856 genes that are differentially expressed in BIK-KO cells as compared to the CRISPR control across neuronal differentiation at undifferentiated (D-3), Induced (D0), and NGN2-neurons at day 14 (NGN2-iN D14) and day 30 (NGN2-iN D30) timepoints. The normal expression pattern of these genes is shown in the CRISPR control cells. N=3 biological replicates. (B) Genes differentially expressed by BIK-KO cells across neuronal differentiation as compared to CRISPR control cells, clustered by expression pattern. N=2 biological replicates for NGN2-iN D14 BIK-KO neurons, and N=3 biological replicates for other timepoints. (C) Dot plot of significantly downregulated gene ontology (GO) terms in BIK-KO undifferentiated hESCs (Undiff, D-3), Induced cells (Induced, D0), and NGN2-neurons (NGN2-iN D14, NGN2-iN D30) identified from RNA-seq analysis shown in (B). (D) Dot plot of significantly upregulated GO terms in BIK-KO undifferentiated hESCs (Undiff, D-3), Induced cells (Induced, D0), and NGN2-neurons (NGN2-iN D14, NGN2-iN D30) identified from RNA-seq analysis shown in (B).

Next, we examined how BIK deficiency impacts the expression of these genes during neuronal differentiation. Comparison of the individual gene expression between BIK-KO and CRISPR controls across differentiation revealed that BIK deficiency results in the downregulation of approximately 80% of the genes during neuronal differentiation (Figure 4B). Few genes (94 DEGs) were increased after induction, and a limited number of genes were induced at NGN2-iN D14 (45 DEGs) and D30 (31 DEGs) (Figure 4B). Similar results were found with the BIK-Het cells where we identified 877 DEGs, many of which overlapped with the BIK-KO DEGs and exhibited similar expression patterns (Supplemental Figure 13).

To examine the specific pathways affected by BIK deficiency, we conducted gene ontology (GO) enrichment analysis on genes differentially regulated at each timepoint. Consistent with the bulk of DEGs emerging after doxycycline addition, the greatest number of significantly enriched GO terms were observed at the induced timepoint, with fewer enriched terms at NGN2-iN D14 and D30 (Figure 4C, 4D). Importantly, among the downregulated GO terms, pathways associated with cell cycle progression and cellular division were prominently enriched at the induced timepoint, consistent with a premature cell cycle exit in the BIK-KO cells (Figure 4C). At later differentiation timepoints, downregulated GO pathways shifted towards organelle organization, neuronal morphology and neurite branching pathways (Figure 4C), mirroring the morphological simplification observed for BIK-deficient neurons at NGN2-iN D14 (Figure 3). Notably, a small number of pathways were upregulated in the BIK-KO cells, including cell morphology pathways after doxycycline induction, and neuronal fate commitment pathways upregulated at NGN2-iN D14 (Figure 4D). Collectively, these data suggest that BIK loss disrupts transcriptomic programs underlying neuronal specification, emphasized by early downregulation of cell cycle genes and failure to efficiently engage neuronal morphogenesis as well as premature activation of neuronal fate commitment programs.

### BIK-deficient neurons exhibit altered Golgi morphology

Among the GO pathways which were downregulated at NGN2-iN D14 was the Cellular Component Organization pathway, a broad category encompassing genes associated with several organelles (Figure 4C). As such, we further analyzed the genes that were differentially expressed at NGN2-iN D14 and performed cellular compartment enrichment analysis. Interestingly, the only organelle that was significantly enriched in the NGN2-iN D14 gene set was the Golgi (69 genes; Figure 5A, Supplemental Table 1).

**Figure 5:**
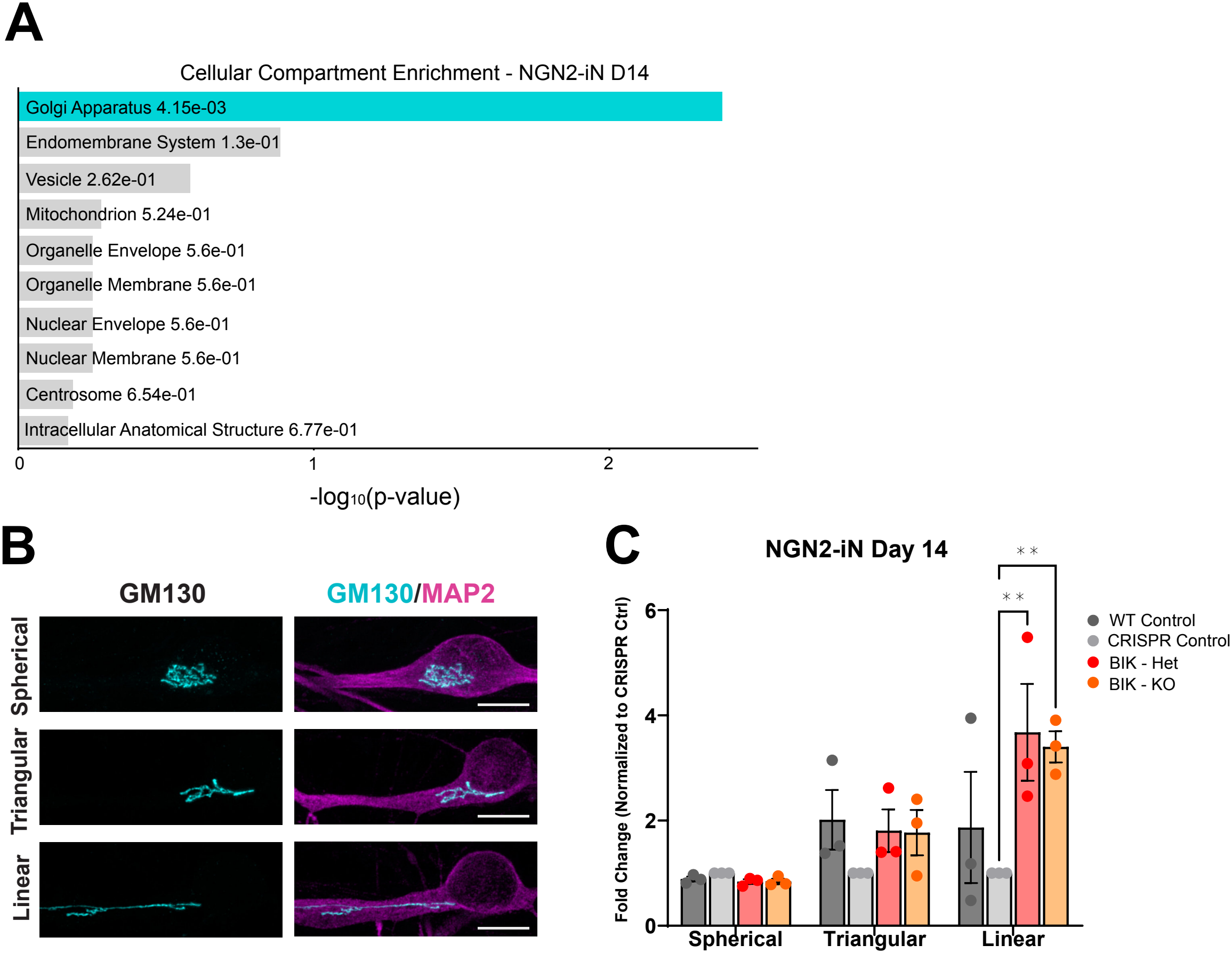
BIK deficiency alters neuronal Golgi morphology. (A) Cellular compartment enrichment downregulated in BIK-deficient (BIK-Het and BIK-KO) neurons at NGN2-iN Day 14, ranked by p-value. (B) Immunofluorescence images of neurons at NGN2-iN Day 14 stained for Golgi apparatus (GM130, cyan), and MAP2 (magenta), highlighting three categories of Golgi morphology: Spherical, Triangular, and Linear. Scale bar = 10µm (C) Quantification of NGN2-iN D14 neuron Golgi apparatus morphology normalized to CRISPR control, represented as fold change. Individual data points of N=3 biological replicates, with error bars representing standard error of the mean. Statistics generated using two-way ANOVA, comparisons to CRISPR control. ** P ≤ 0.01

To determine whether the downregulation of Golgi-associated genes resulted in any morphological changes, we examined Golgi structure using immunofluorescence against GM130 (cis-Golgi marker) and MAP2 (neuronal marker). Golgi morphology was separated into three categories: spherical (compact and against the nucleus), triangular (nestled against the nucleus but extending into the neurites), and linear (localized away from the nucleus and markedly within the neurites) (Figure 5B). While spherical Golgi structures were the most abundant in all genotypes (Supplemental Figure 14), we found that the BIK-Het and BIK-KO neurons displayed significantly more linear Golgi as compared to the CRISPR control neurons at NGN2-iN D14 (Figure 5C). These results were particularly relevant in the context of the reduced dendritic complexity observed in the BIK-deficient neurons (Figure 3B, C) as the movement of Golgi into dendrites and its subsequent fission into Golgi outposts is known to be important for establishing dendritic branchpoints ^45, 46, 47, 48^.

### Neuronal specification marker BRN2 is decreased in BIK-deficient neurons

The phenotypes we observed in the BIK-deficient neurons all suggest that BIK is important for optimal development of neurons. Indeed, several GO pathways related to neuronal specification and cell fate commitment were downregulated in the BIK-KO neurons, both at NGN2-iN D14 and D30 (Figure 4C). Examining the downregulated DEGs revealed several transcription factors associated with terminal neuronal fate commitment including BRN2 (POU3F2) at NGN2-iN D14 and D30, and BRN1 (POU3F3) at D30 (Supplemental Figure 15 A, B) ^49, 50^. As such, to examine whether these transcriptional changes resulted in altered protein expression, we quantified BRN2+ neurons by immunofluorescence across differentiation timepoints (NGN2-iN D7, D14, D30) (Figure 6A, B). Both the BIK-Het and the BIK-KO cells exhibited a significant loss of BRN2+ nuclei at every time point of differentiation compared to the WT and CRISPR control neurons (Figure 6A, B). Taken together, these results suggest that BIK-deficient cells, while capable of differentiating into neurons, fail to maintain programs controlling their terminal neuronal fate.

**Figure 6:**
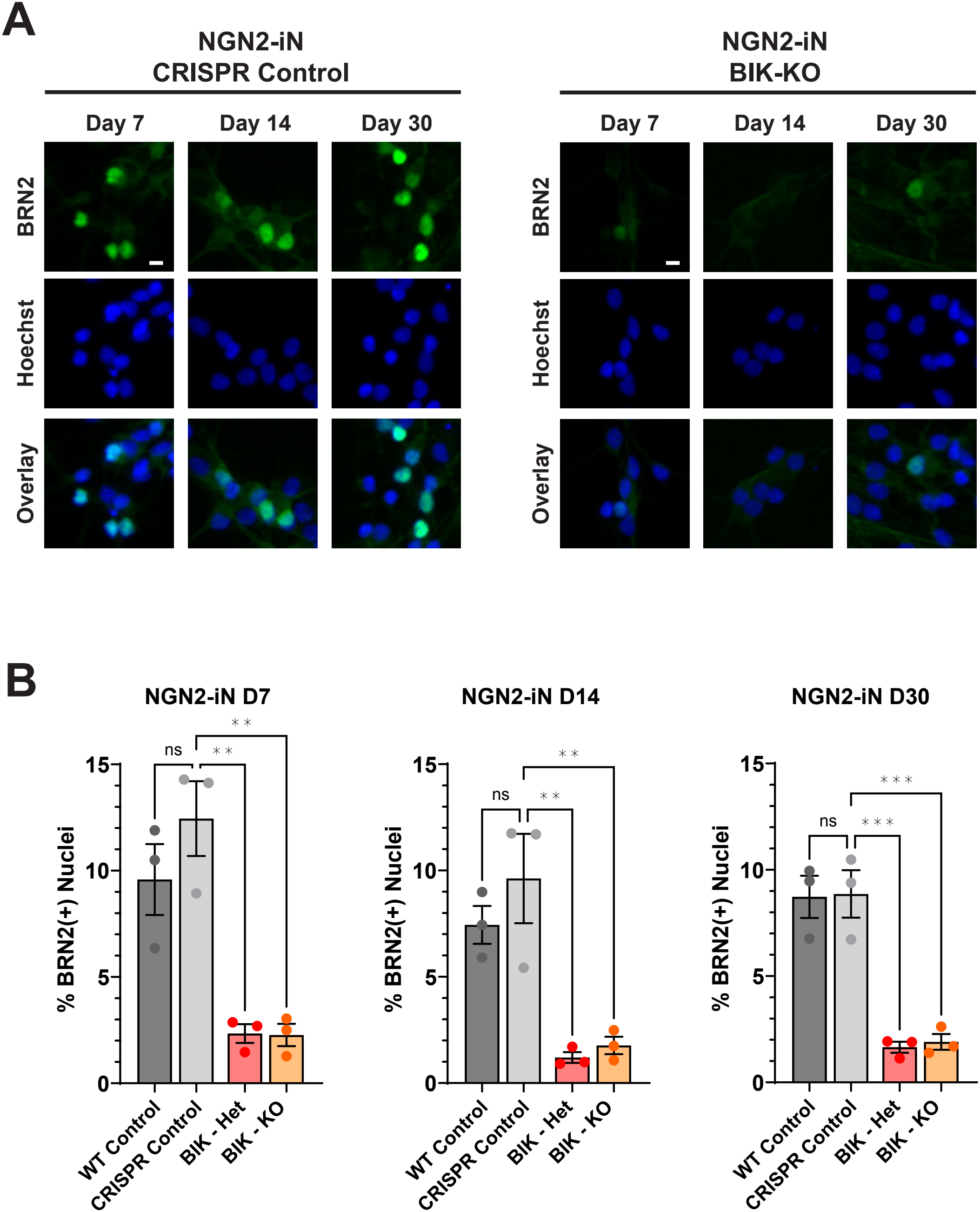
BIK-deficient cells display decreased neural identity transcription factor BRN2. (A) Immunofluorescence images of CRISPR control and BIK-KO neurons stained for BRN2 (green) and Hoechst (blue) at NGN2-iN day 7, 14, and 30. Scale bar = 10µm (B) Quantification of percent BRN2 positive nuclei in WT control, CRISPR control, BIK-Het, and BIK-KO neurons at NGN2-iN Day 7, 14, and 30. Individual data points of N=3 biological replicates with error bars representing standard error of the mean. Statistics generated using One-way ANOVA with comparison to CRISPR control. ** P ≤ 0.01; *** P ≤ 0.001

## Discussion

Apoptotic proteins are increasingly recognized to serve multiple functions beyond cell death, yet the non-canonical roles of BH3-only proteins during neuronal development remain largely unexplored. Here, we identified a novel role for the pro-apoptotic BH3-only protein BIK in optimal neuronal differentiation and development. Loss of BIK does not affect stem cell identity nor apoptotic dynamics but substantially disrupts optimal neuronal differentiation resulting in neurons with decreased neurite complexity, aberrant Golgi morphology and altered neuronal transcription patterns. Strikingly, these defects were observed in both BIK-heterozygous (BIK-Het) and BIK-homozygous (BIK-KO) knockout neurons across all measures, suggesting that BIK expression is tightly regulated during optimal neuronal differentiation and that even partial loss is sufficient to disrupt this process. Together, these findings implicate BIK as an unexpected regulator of optimal neuronal differentiation, broadening the functional repertoire of BCL-2 family proteins beyond their canonical roles in apoptosis.

Nervous system development relies on phases of rapid proliferation of neural progenitor cells, followed by cell cycle exit and neuronal differentiation ^51, 52^. The timing and context of cell cycle exit is critical for proper neuronal specification, and several cell cycle proteins are also well known to have functions in differentiation ^51, 52, 53^. Multiple cyclin proteins have established roles in neuronal differentiation ^54, 55, 56^ and synapse formation ^57, 58^ and cyclin-dependent kinase (CDK) inhibitors are known to promote neuronal migration and repress progenitor-associated genes ^59, 60, 61^. In this context, the premature downregulation of cell cycle genes observed in BIK-deficient neurons (*e.g.* CDK6, CCND3, and CCNE1) indicates that altered cell cycle dynamics are likely to contribute to the neuronal defects that manifest in the absence of BIK.

Consistent with a broader failure of optimal neuronal differentiation, BIK-deficient neurons displayed a significant and persistent reduction in the neuron identity-associated transcription factor BRN2 (POU3F2). BRN2, and the closely related BRN1 (POU3F3), are expressed in both cortical progenitor cells and in neurons where they are thought to transcriptionally regulate progenitor proliferation, neuronal fate commitment, upper-layer gene expression, and migration ^49, 50, 62, 63^. While control and BIK-deficient cells generated similar numbers of neurons, we observed decreased levels of BRN2 and BRN1 expression in the BIK-Het and BIK-KO cells, and fewer BRN2+ neurons *via* immunofluorescence. The precise mechanism by which BIK-deficiency impairs sustained BRN2 expression and neurite complexity remains to be determined.

In addition to defects in neuronal differentiation, transcriptomic analysis of BIK-deficient neurons also revealed downregulation of Golgi-associated genes at NGN2-iN D14. These transcriptional results accompanied a significant change in Golgi morphology, with more Golgi being elongated and within the dendrites rather than spherical and perinuclear. Golgi morphology is highly dynamic during neuronal development. During early neurodevelopment the somatic Golgi transiently extends into the primary dendrite to establish neuronal polarity and support directed migration, before resolving into a more stable perinuclear configuration as neurons mature ^45, 47, 48^. Coincident with this maturation, smaller Golgi elements including outposts and satellites are distributed throughout the dendrites, with Golgi outposts in particular localizing to sites of dendritic branching ^45, 46, 47, 48^. We observed a significant increase in linear Golgi in the BIK-deficient neurons, possibly reflecting a transient population of the cells stalled in an immature Golgi state. We also observed a significant decrease in cytoskeleton organization genes during induction and at NGN2-iN D14, an intriguing finding as Golgi outposts are trafficked along microtubules into the dendrites. Given our results showing decreased neuronal complexity, we speculate that the BIK-deficient neurons may fail to establish Golgi outposts, thus contributing to the defective dendrite branching.

While our study provides important insight into a non-canonical role for BIK, it remains unknown how BIK mechanistically affects optimal neuronal differentiation. BIK is canonically localized to the endoplasmic reticulum (ER) ^64, 65, 66, 67^, and it is unclear how an ER-resident apoptotic protein influences cell cycle exit, transcriptional programs driving neuronal fate, and Golgi morphology. Notably, our RNA-seq analysis did not reveal any genes associated with ER stress, suggesting that the observed phenotypes are not the result of disrupted ER homeostasis. While BIK has no known role at the Golgi, the functional connection between the ER and Golgi through vesicular trafficking raises the possibility that BIK loss may influence Golgi morphology indirectly through disruption of ER-Golgi communication. However, the precise mechanism by which BIK loss leads to the neuronal differentiation defects we describe remains an important question for future investigation.

Altogether, our results are consistent with a model of BIK deficiency causing premature exit from the cell cycle, thus generating neurons that quickly initiate neuronal fate programs, yet stall in an immature state. Simplified dendritic branching, reduced BRN2+ neurons, and a shift towards an immature Golgi morphology are all distinct phenotypes manifesting from a common failure of developmental timing. Together these findings suggest that BIK coordinates multiple aspects of neuronal differentiation independent of its canonical apoptotic function.

## Supporting information

DEGs BIK KO vs Control

DEGs BIK Het vs Control

## Acknowledgements

We would like to thank the Deshmukh lab for feedback on this project and for their support. This work was funded by NIH R01 grant GM118331 to MD. UNC Neuroscience Microscopy Core is supported in part by NIH P50 grant HD103573.

## Methods

**\*Antibody, Primer, and PCR cycle information in Materials and Methods Tables.**

### Stem Cell Culture

Human embryonic stem cell lines H9 (WA09) were obtained from WiCell Research Institute (Madison, WI). Stem cells were maintained on hES cell qualified Matrigel (Corning, Catalog # 354277) in StemFlex medium (Gibco, Catalog # A3349401) and passaged in the presence of ROCK inhibitor Y-27632 (Sigma-Aldrich, Catalog # Y0503). H9 (WA09) cells were used for CRISPR gene editing.

### Genome editing of BIK locus using CRISPR/Cas9

sgRNAs were ordered from Thermo Fisher Scientific (CRISPR883601_SGM; CGATTCTTTGGAATGCATGG) and Synthego (CGTAGATGAAAGCCAGACCC) and were delivered into H9 cells along with recombinant True Cut Cas9 Protein v2 (Invitrogen, Catalog # A36498) using the Neon Transfection system (Invitrogen, Catalog # MPK5000). H9 cells (1 × 10^5^ cells) were electroporated with 33 pmols of each sgRNA and 5 μg/mL Cas9 diluted in 10 μL buffer R, using Neon program 17 (850V, 30ms, 2 pulses). Seventy-two hours after electroporation, H9 cells were collected and editing efficiency was assessed using the GeneArt Genomic Cleavage Detection Kit (Invitrogen, Catalog # A24372). Cell pools with good indel percentage were dissociated into single cells and seeded on 96-well plates coated with Matrigel. After 2 weeks, the genomic DNA of single-cell colonies was extracted, and the BIK gene was amplified using primers flanking the sgRNA target sites. Sanger sequencing confirmed the gene knockout (Eton Bio, San Diego, CA). Single-cell clones which were negative for any insertion or deletion at the target site, as per the sequencing data analysis, were selected as negative controls for the study (CRISPR Control).

### Genotyping of BIK-heterozygous and BIK-knockout stem cells

Wildtype control (H9), CRISPR control, BIK-heterozygous (BIK-Het), and BIK-homozygous (BIK-KO) knockout undifferentiated stem cells were collected and genomic DNA (gDNA) isolated using the Nucleospin Blood Mini Kit (Macherey-Nagel, Catalog # 740951.50) as per manufacturer’s guidelines. gDNA concentration and purity was quantified using a UV-Vis spectrophotometer (Thermo Scientific, Catalog # ND-ONE-W). BIK gDNA primers were designed around the sgRNA cut sites in Exon2 and Exon4 (full sequences listed in the Materials table). Platinum II Hot-Start Taq (Invitrogen, Catalog # 14000013) was used for amplification of both the smaller BIK-Exon2 and BIK-Exon4, as well as the larger product spanning BIK-Exons 2,3 and 4. Briefly, 750ng of genomic DNA was added to a 30 µL PCR reaction for amplification of various regions of interest within the BIK genomic sequence. The PCR reaction was placed in the thermal cycler with varying extension times depending on the size of the amplicon (Methods table). Following the thermal cycler protocol, amplicons were visualized by way of gel electrophoresis using 1.5% Agarose (Sigma-Aldrich, Catalog # A9539-500G) gel with SybrSafe (Invitrogen, Catalog # S33102). 10 µL of PCR product, along with 7.5µL of DNA Ladder (Thermo Scientific, Catalog # SM1333) was loaded per well and gels imaged using the iBright 1500 Imaging System (Invitrogen, Catalog # A44114).

For gel purification and sequencing, amplicons were visualized using a benchtop UV Transilluminator (Spectroline, Catalog # TR302) and excised from the agarose gel, after which amplicons were purified using the QIAquick Gel Extraction Kit (Qiagen, Catalog # 28704) following the manufacturer’s recommendations. Purified PCR products were sent for sequencing using the Plasmidsaurus (Louisville, KY) Standard Purified Linear/PCR sequencing service. The results of the sequencing were analyzed using SnapGene (from Dotmatics; available at snapgene.com). Representative figures showing sequencing results were created using Adobe Illustrator (version 30.0; Adobe Inc., San Jose, CA).

### Trilineage Differentiation Assay

Trilineage differentiation assay was performed using the STEMdiff Trilineage Differentiation Kit (STEMCELL Technologies, Catalog # 05230) as per manufacturer’s protocol. Cells were seeded at the following densities: Mesoderm – 500K cells/well in 6-well plate; Endoderm and Ectoderm – 800K cells/well in 12-well plates. Per manufacturer protocol, Mesoderm and Endoderm cells were collected and pelleted at DIV 5, and Ectoderm was collected at DIV 7. RNA was isolated using the RNeasy Plus Mini Kit (Qiagen, Catalog # 74134) per manufacturer protocol, and cDNA was prepared using the High-Capacity cDNA Reverse Transcription Kit (Applied Biosystems, Catalog # 4374966). TaqMan hPSC scorecard panel in 384 wells (Applied Biosystems, Catalog # A15870) was used to verify pluripotency and trilineage differentiation of samples. Results were visualized using the TaqMan hPSC scorecard analysis software available from Thermo Fisher Scientific.

### Karyotyping

Wildtype Control (H9), CRISPR control, BIK-Het, and BIK-KO hESCs were seeded in a 6-well plate and sent to KaryoLogic (Durham, NC) for analysis. 20 metaphases were counted and analyzed per genotype.

### NGN2-induced Neuronal Differentiation

WT, CRISPR control, BIK-Het, and BIK-KO cells were differentiated into neurons as previously described ^68^ with minor modifications ^43^. Briefly, on Day −3, cells at 70-80% confluency were split and treated with Induction medium (KnockOut DMEM/F12, Gibco, Catalog # 12660012) containing doxycycline (1µg/ml) (Sigma-Aldrich, Catalog # D9891) and ROCK inhibitor (Y-27632, 10µM). At Day −2, media was changed with Induction media without the ROCK inhibitor. Cells were split again on Day 0 in Cortical medium composed of BrainPhys Neuronal Medium (STEMCELL Technologies, Catalog # 05790), doxycycline (1 µg/ml), BDNF (10µg/mL) (PeproTech, Catalog # 450-02), GDNF (10µg/mL) (PeproTech, Catalog # 450-10), NT-3 (10µg/mL) (PeproTech, Catalog # 450-03), 5-Fluoro-2’-deoxyuridine (0.5µM) (Sigma-Aldrich, Catalog # F0503), and uridine (0.5µM) (Sigma-Aldrich, Catalog # U3003). Cortical medium was changed (half media change) every 3-4 days. 5-Fluoro-2’-deoxyuridine and uridine were removed from the medium after Day 7.

### Nociceptive Neuron Differentiation

Nociceptive neuronal differentiation protocol ^69^ was adapted as follows: hESCs were cultured until 70-80% confluency after which they were single cell split using Accutase (Sigma-Aldrich, Catalog # A6964) and seeded at 20,000 cells/cm^2^ in the presence of 10uM ROCK inhibitor-supplemented mTeSR1 (STEMCELL Technologies, Catalog # 85850). Cells were grown in mTeSR1 until ∼85% confluent, after which nociceptive neuron differentiation was initiated using the following media compositions added at specific days of differentiation:

#### KSR medium

KO DMEM media supplemented with KnockOut Serum Replacement (Gibco, Catalog # 10828028), L-glutamine (1mM) (Gibco, Catalog # 25030081), MEM-NEAA (Gibco, Catalog # 11140050) (100µM), BME (0.1mM) (Sigma-Aldrich, Catalog # M3148).

#### N2 medium

482.5mL Neurobasal media (Gibco, Catalog # 21103049) supplemented with 0.775g of D-glucose (Thermo Scientific Chemicals, Catalog # A16828.36), B27 Supplement, minus vitamin A (1X) (Gibco, Catalog # 12587010), N2 supplement (1X) (Gibco, Catalog # 17502048) and L-glutamine (1mM) (Gibco, Catalog # 25030081).

#### *M1 Medium* (Days 0,1)

KSR medium with LDN193189 (100nM) (STEMCELL Technologies, Catalog # 72147), SB431542 (10µM) (Selleckchem, Catalog # S1067).

#### *M2 Medium* (Days 2, 3)

KSR medium with LDN193189 (100nM), SB431542 (10 µM), CHIR99021 (3 µM) (Selleckchem, Catalog # S1263), SU5402 (10 µM) (Selleckchem, Catalog # S7667), DAPT (10 µM) (Selleckchem, Catalog # S2215).

#### N2-25 Medium (Days 4,5)

KSR media (75%) and N2 media (25%) supplemented with LDN193189 (100nM), SB431542 (10µM), CHIR99021 (3µM), SU5402 (10µM) and DAPT (10µM).

#### N2-50 Medium (Days 6,7)

KSR media (50%), N2 media (50%) supplemented with CHIR99021 (3µM), SU5402 (10µM), DAPT (10µM).

#### N2-75 Medium (Days 8,9)

KSR media (25%), N2 media (75%) supplemented with CHIR99021 (3µM), SU5402 (10µM), DAPT (10µM).

#### N2-100 Medium (Days 10+)

N2 media (100%) supplemented with NGF (25 ng/ml) (PeproTech, Catalog # AF-450-01), BDNF (25ng/mL) (PeproTech, Catalog # 450-02), GDNF (25ng/mL) (PeproTech, Catalog # 450-10).

RNA was collected in TRI Reagent (Zymo Research, Catalog # R2050-1-200) at various timepoints for RT-qPCR.

### Immunofluorescence

For immunofluorescence, cells were seeded on either Ibidi 8-chamber slides (Ibidi, Catalog # 80806) coated with either Matrigel for stem cells, or 0.01% PLO (Sigma-Aldrich, Catalog # P3655) and 10ug/mL Laminin for neurons (Gibco, Catalog # 23017-015). Cells were fixed with 4% formaldehyde (Sigma-Aldrich, Catalog # F8775) at room temperature for 15 minutes and blocked with 4%BSA (Sigma-Aldrich, Catalog # A7030) with 0.1% fresh Triton X-100 (Thermo Scientific, Catalog # 28314) for one hour at room temperature. Cells were probed for pluripotency markers (OCT4, SOX2, NANOG, SSEA4), neuronal markers (MAP2, BRN2), or organelle markers (GM130) overnight at 4° C. Secondary AlexaFluor antibodies were incubated at 1:1000 dilution for 1hour at room temperature. Hoechst 33342 (Invitrogen, Catalog # H3570) was used at 1:10,000 for 10 minutes before one final PBS wash and adding Ibidi chamber mounting medium (Ibidi, Catalog # 50001). Images were captured on a Leica DMi8 widefield microscope with Leica DFC9000 cMOS camera using the Leica LASX. Full list of antibodies provided in the materials table.

### RT-qPCR

Samples were collected in TRI Reagent at indicated timepoints of differentiation and RNA isolated using a modified Pico Pure RNA-extraction column protocol (Applied Biosystems, Catalog # KIT0204). Briefly, after a 5-minute room temperature incubation, a 1:5 volume of chloroform (Sigma-Aldrich, Catalog #C2432) was added to the volume of TRI Reagent and samples were inverted to mix well. Samples were centrifuged at 4 °C and 12,000 x g for 15-minutes, after which the aqueous phase of each sample was transferred to a clean 1.5mL Eppendorf tube (USA Scientific, Catalog # NC9525264), and 1:1 volume of 70% Ethanol was added to each sample and mixed with pipetting. Cell extract mixes were then pipetted into conditioned Pico Pure columns and RNA was bound to the column by centrifuging at 100 x g for 2-minutes. 100 µL of Wash Buffer 1 (Pico Pure Kit) was applied to the columns and columns centrifuged for 1-minute at 8,000 x g. The columns then were treated with DNase by applying 40 µL of DNase treatment made up of 10 µL of DNase and 30 µL of RDD buffer (Qiagen, Catalog #79254) and let incubate in room-temperature for 15-minutes. Following the incubation, 40 µL of Wash Buffer 1 was applied to the column before centrifuging at 8,000 x g for 30-seconds. Following this, 200 µL of Wash Buffer 2 (Pico Pure Kit) was applied to the columns and centrifuged at 8,000 x g for 1-minute. Next, 3 sets of washes with 200 µL of 80% Ethanol were performed, followed by 8,000 x g centrifugation for 1-minute. Once the washes were completed, 15 µL of pre-warmed (55 °C) molecular grade water (Corning, Catalog #46-000-CV) was applied to the columns and membranes were left to incubate at room-temperature for 2-minutes before centrifugation at 16,000 x g for 1-minute to elute the RNA. The concentration and purity of RNA isolated from samples were quantified using a UV-Vis spectrophotometer (Thermo Scientific, Catalog # ND-ONE-W).

cDNA was generated using High-Capacity cDNA Reverse Transcription Kit (Applied Biosystems, Catalog #4374966) per manufacturer’s recommendations. RT-qPCR was completed using SybrGreen (Applied Biosystems, Catalog # A25742). Full list of primers used are supplied in the Materials table. Reactions were completed in 384-well plates and loaded into QuantStudio™ 5 Real-Time PCR System (Applied Biosystems, Thermo Fisher Scientific) with the program as described in the Methods table. Each reaction was run in 6 technical replicates divided across 2 plates. Results were interpreted by first normalizing to h18S housekeeper (ΔCt), then to the undifferentiated cells (ΔΔCt) and finally representing the fold change (2-ΔΔCt) in expression between the samples.

### Neuronal Complexity and Sholl Analysis

Neurons cultured in Ibidi µ-Slide 8-well high chamber slides (Ibidi, Catalog # 80806) and sparsely transfected with EGFP-N1 cell fill (Clontech, Catalog # 6085-1) using 1uL Lipofectamine LTX (Invitrogen, Catalog # A12621), 0.5ug of DNA, and 10uL of Neurobasal medium (Gibco, Catalog # 21103049) per transfected well at Day 12.

Transfected cells were fixed with 4% formaldehyde on Day 14. 15-23 neurons in each cell line were imaged per biological replicate using a Leica DMi8 widefield microscope. Z-stacks were taken using a HC Pl APO 40X oil objective and the max intensity projection generated using FIJI/Image J (v1.54p). Max intensity projections were used to generate neuron tracings using the SNT Neuroanatomy plugin in Image J, and the Sholl analysis and complexity measurements generated using the SNT Sholl analysis and Batch measure function.

### Bulk RNA sequencing

Library preparation and bulk RNA sequencing was completed by Novogene (Sacramento, CA). Briefly, mRNA was purified from total RNA using poly-T oligo-attached magnetic beads. After fragmentation, the first strand cDNA was synthesized using random hexamer primers followed by the second strand cDNA synthesis. After end repair, A-tailing, adapter ligation, size selection, amplification, and purification, the library was checked with Qubit, RT-qPCR, and Bioanalyzer for size distribution detection. Quantified libraries were pooled and sequenced on the NovaSeq X Plus Series. Samples were sequenced to an average depth of ∼80 million paired-end reads per sample (range: 58.5–105.9 million).

### RNA sequencing analysis

RNA-seq data was processed using the Nextflow (v24.04.2) nf-core/rnaseq pipeline ^70^. Briefly, the nf-core/rnaseq pipeline performed the following default steps. Library strandedness was automatically inferred using Salmon (v1.10.3) ^71^, and sequencing adapters were removed using Trim Galore (v0.6.10) and cutdadapt (v4.9). Reads were aligned to the GRCh38 reference using STAR (v2.7.11b) and transcript level quantification was performed with Salmon. Duplicates were marked with Picard (v3.1.1) but not removed. Post-alignment quality control was evaluated with Qualimap (v2.3) and RSeQc (v5.0.2), among others. One sample (BIK-KO, iN D14, Replicate 1) was excluded from differential expression analysis due to a high duplicate-read percentage, consistent with a low-complexity library likely resulting from reduced RNA recovery during extraction; DEGs were re-called following its exclusion. A comprehensive list of pipeline steps, software, and citations for the nf-core/rnaseq pipeline can be found on the nf-core/rnaseq website. Downstream differential expression analysis was performed with DESeq2 (v1.46.0) ^72^ in R (v4.4.0)(R Core Team (2024). R: A Language and Environment for Statistical Computing. R Foundation for Statistical Computing, Vienna, Austria. https://www.R-project.org.). Differentially expressed genes were identified using DESeq2’s lfcShrink function with type set to ashr, and filtering to only those that had an adjusted p-value of ≤ 0.05. gProfiler (v0.2.3) g:GOSt was used to identify significant ontologies and pathways, again using a cutoff of p ≤ 0.05. All time course DEGs were identified by contrasting the given timepoint to the undifferentiated timepoint. DESeq2 VST normalized values were used as expression values for downstream analyses. For absolute gene expression values like BIK, the VST normalized value for the given gene was subtracted by the overall minimum VST value. Expression heatmaps were generated in Morpheus using VST-normalized gene expression values centered on a per-gene basis by subtracting the mean expression of the undifferentiated samples. UpSet plots were generated using the python (v3.11.7) upsetplot package.

### Stem Cell Apoptosis Assay

Undifferentiated cells were plated in the presence of 5 μM ROCK inhibitor as single cells at 100K cells per well in StemFlex onto Matrigel coated 12-well plates and cultured for 48-hours. On the day of the experiment, wells were washed twice with 1X DPBS-/- (Gibco, Catalog # 14190144) before incubating with StemFlex containing two-drops per mL NucBlue Reagent (Invitrogen, Catalog # R37605) for 15-mins at 37 °C. After the incubation 5 randomly assigned spots of each well were imaged using Leica DMi8 inverted microscope and LAS X software on 10X magnification and 1.6X optical zoom.

Following the baseline imaging, cells were treated with StemFlex in the presence of 5 µM ROCK inhibitor, and either 5 µM Etoposide (Sigma-Aldrich, Catalog # E1383) or DMSO (Sigma-Aldrich, Catalog # D2650) control were prepared in StemFlex containing 5 µM ROCK inhibitor at 37°C for 5-hrs. Following the incubation, the media was aspirated, and the wells were washed twice with 1X DPBS-/- before applying fresh StemFlex media for imaging. The same locations were imaged post-incubation using the Leica DMi8 inverted microscope. The cell counts pre- and post-incubation were obtained by an automated macro plugin to count total number of nuclei. Cell survival was quantified as the number of remaining nuclei / number total initial nuclei.

### Golgi Analysis

Neurons were fixed on Day 14 and the Golgi apparatus visualized using the GM130 antibody. Mosaic tile images of the Ibidi chamber slides were obtained for all genotypes (N=3). Each Golgi per cell was manually counted (96-197 Golgi per genotype per biological replicate) and sorted into three morphological categories: spherical – perinuclear and condensed; triangular – nestled against the nucleus but extending into the neurites; linear – long string like Golgi entering the neurites. Percent spherical, triangular, and linear Golgi was calculated as percent of total Golgi counted. Results were normalized within the same Golgi category to the CRISPR control (*e.g.* BIK-KO spherical vs CRISPR-ctrl spherical).

### Neuronal Differentiation Count

Samples were fixed at Days 7, 14, and 30 of neuronal differentiation and stained for Hoechst, MAP2, and BRN2. 5-7 fields of view were taken per well per replicate, and the number of nuclei counted *via* the Hoechst macro plugin as was previously described for the stem cell apoptosis assay. The total number of nuclei for that cell line and biological replicate were then divided by the number of fields, giving a final quantification of number of neurons per field of view. Treatment with antimitotic removed non-neuronal cells, and neuronal identity of counted nuclei was verified with presence of positive MAP2 signal.

### Statistical Analysis

All experiments except RNA-seq analysis were completed using three biological replicates with each biological replicate representing an independent neuronal differentiation. BIK-deficient (BIK-Het, BIK-KO) cells were consistently compared to the CRISPR control cells. CRISPR control and Wildtype Control (H9s) did not significantly differ from each other in phenotypic analysis and in the RNA-seq data. Data are presented as mean ± SEM except where otherwise stated in the figure legends. SEM was used to represent the precision of the mean estimate across independent biological replicates (N=3), as each replicate represents an independent differentiation experiment. For RNA-seq, all samples were completed with N=3 except for BIK-KO iN D14, where N=2 following exclusion of one sample due to library quality. All statistics except for RNA-seq were completed using GraphPad Prism (V10.4.1), with specific statistical analysis used specified in the figure legends.

### AI assistance

Large language models (Claude, Anthropic) were used to generate FIJI macro for apoptotic assay counts and in editing of this manuscript.

## Materials Tables

### Primers

<u>BIK Genotyping</u>

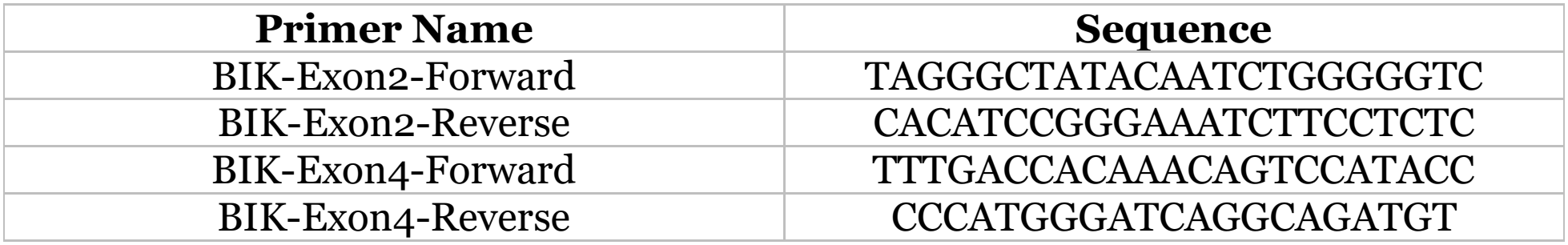

<u>BH3-only RT-qPCR</u>

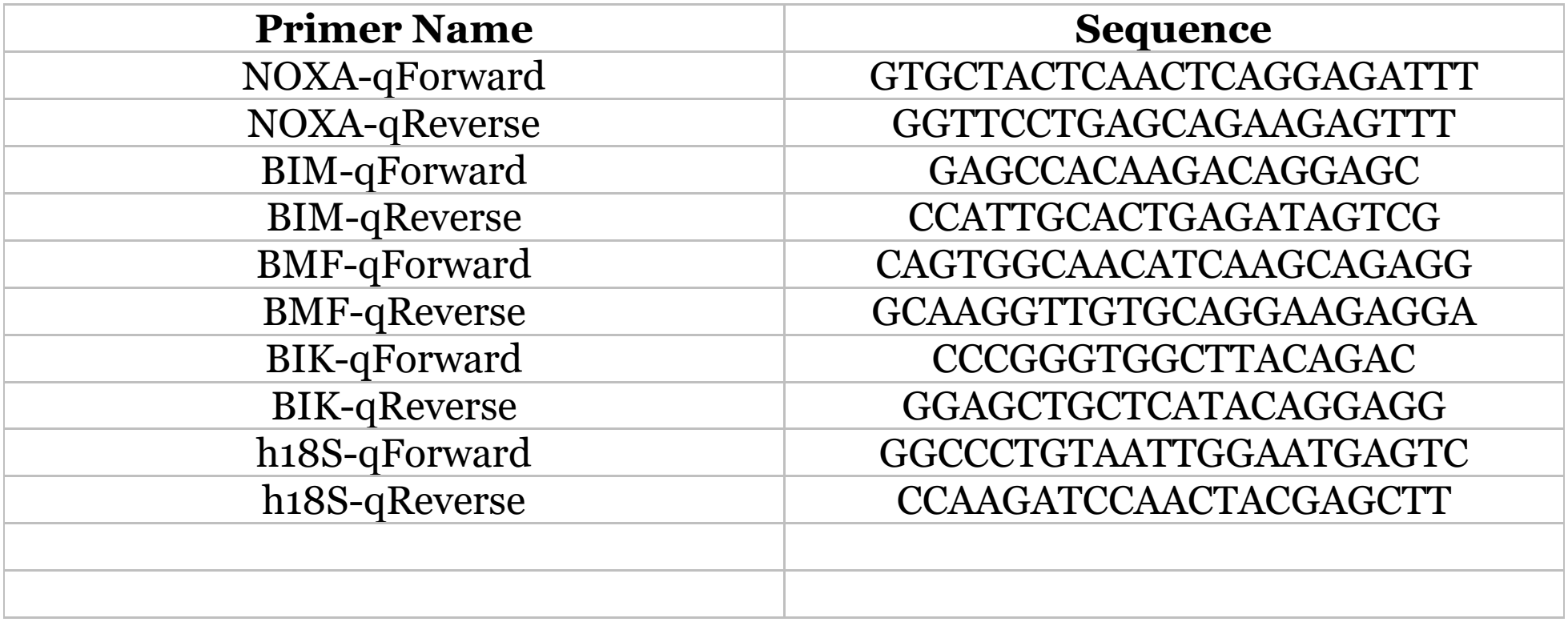

### Antibodies

| **Target** | **Supplier** | **Catalog #** | **Working Dilution** |
|---|---|---|---|
| Nanog | R & D Systems | AF1997 | 1:100 |
| Oct4 | Abcam | ab19857 | 1:1000 |
| SSEA4 | Abcam | MC813-70, ab16287 | 1:200 |
| Sox2 | R & D Systems | MAB2018 | 1:100 |
| Map2 | Abcam | Ab302487 | 1:300 |
| Brn2 | Cell Signaling | 12137 | 1:1000 |
| GM130 | Abcam | Ab41880 | 1:300 |
| AlexaFluor 2° | Thermo |  | 1:1000 |

## Methods Tables

### PCR programs

<u>BIK Genotyping</u>

| **Temperature** | **Time** | **Cycles** |
|---|---|---|
| 94 °C | 4 mins | 1X |
| 94 °C | 15 secs | 35X |
| 60 °C | 15 secs |  |
| 68 °C | 45 secs / 4 mins |  |
| 4 °C | ∞ | 1X |

<u>Trilineage Scorecard qPCR</u>

| **Temperature** | **Time** | **Cycles** |
|---|---|---|
| 50 °C | 2-minutes | 1X |
| 95 °C | 10-minutes | 1X |
| 95 °C | 15-seconds | 40X |
| 60 °C | 1-minute |  |

<u>BH3-only RT-qPCR</u>

| **Temperature** | **Time** | **Cycles** |
|---|---|---|
| 50 °C | 2-minutes | 1X |
| 95 °C | 2-minutes | 1X |
| 95°C | 1-second | 40X |
| 60 °C | 30-seconds |  |
| 95 °C | 1-second | 1X |
| 60 °C | 20-seconds | 1X |
| 95 °C | 1-second | 1X |

---

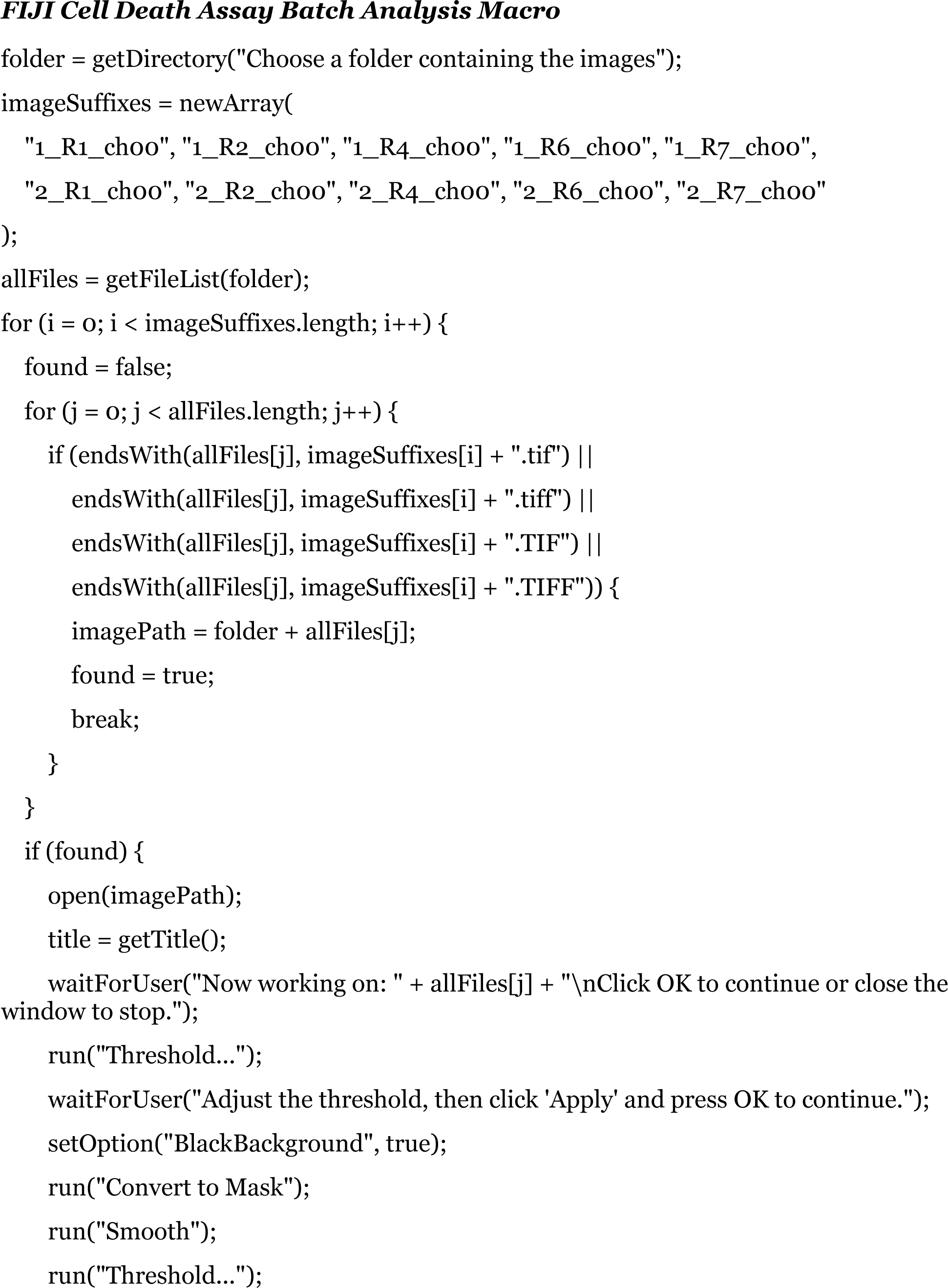
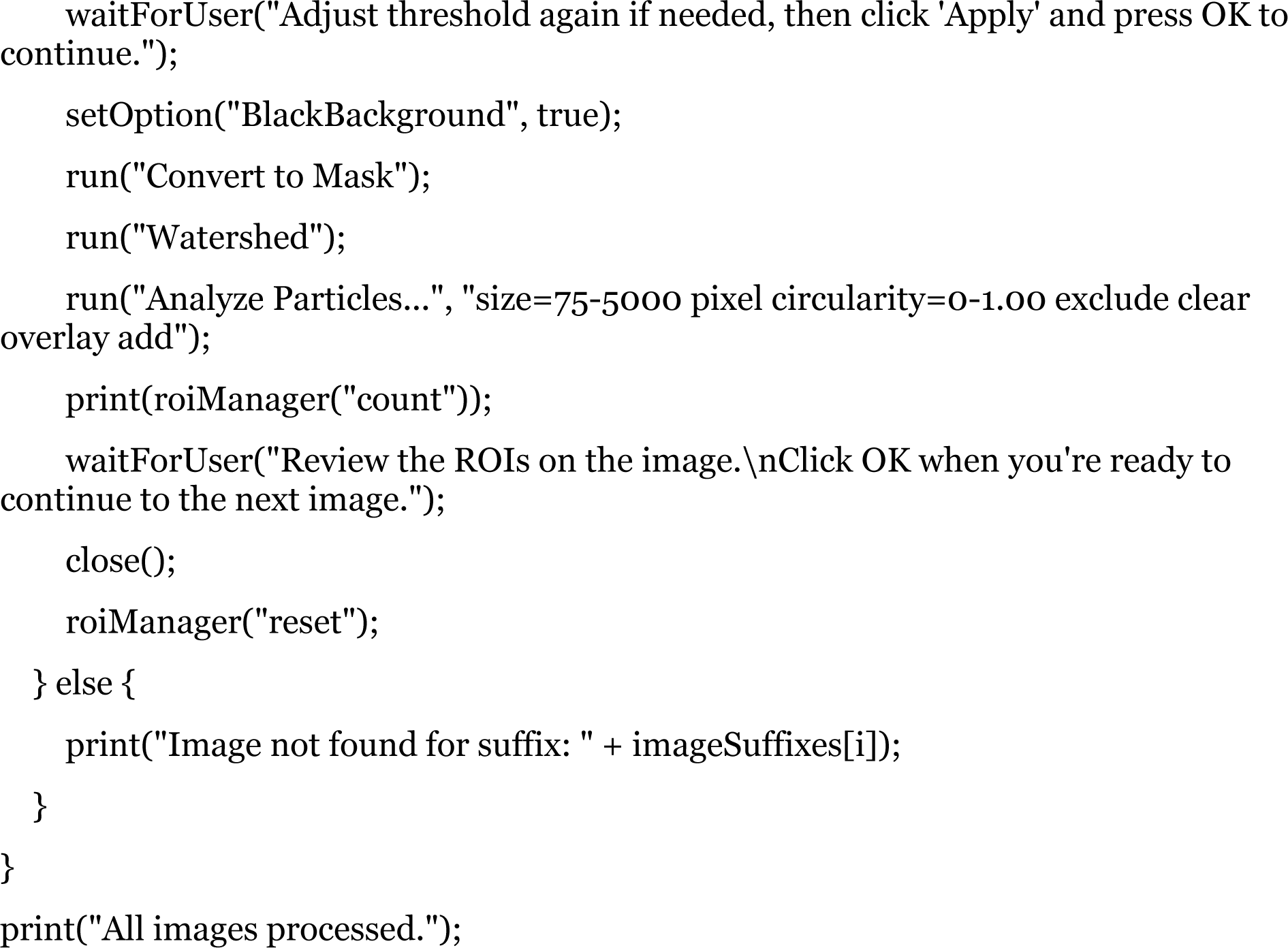

## Author Contribution Statement

RB, SR, and MD designed this study; RB and SR performed development of methodology; RB and DK generated differentiated cell models and timepoint samples; SR, RB, and DK provided acquisition, analysis, and interpretation of data, and statistical analysis; AH and DK performed RNA-seq analysis; AB, MCZ, and SC provided technical and material support; MD provided funding and material support. SR and DK performed writing of the paper and generation of figures, and RB, DK, and MD performed critical review and revision of the paper. All authors read and approved the final paper.

---

**Supplemental Figure 1:**
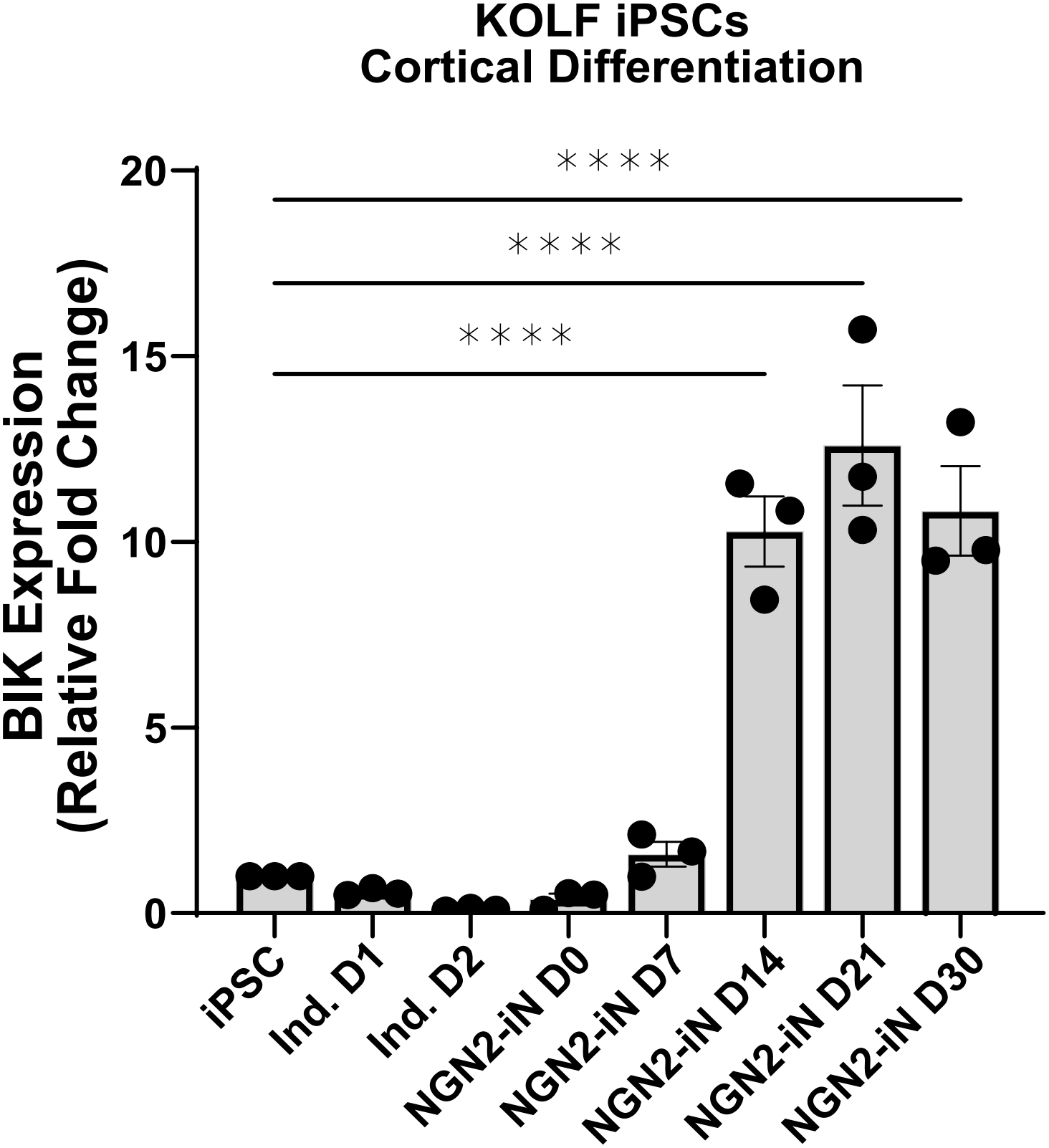
BIK mRNA levels are increased during neuronal differentiation of KOLF iPSCs. RT-qPCR of BIK during NGN2-iN differentiation of KOLF iPSCs. Individual data points of N=3 biological replicates with error bars representing standard error of the mean. Fold change relative to iPSC (Undifferentiated, Day −3). Statistical differences were examined by one-way ANOVA compared to undifferentiated iPSCs (iPSC). **** P ≤ 0.0001

**Supplemental Figure 2:**
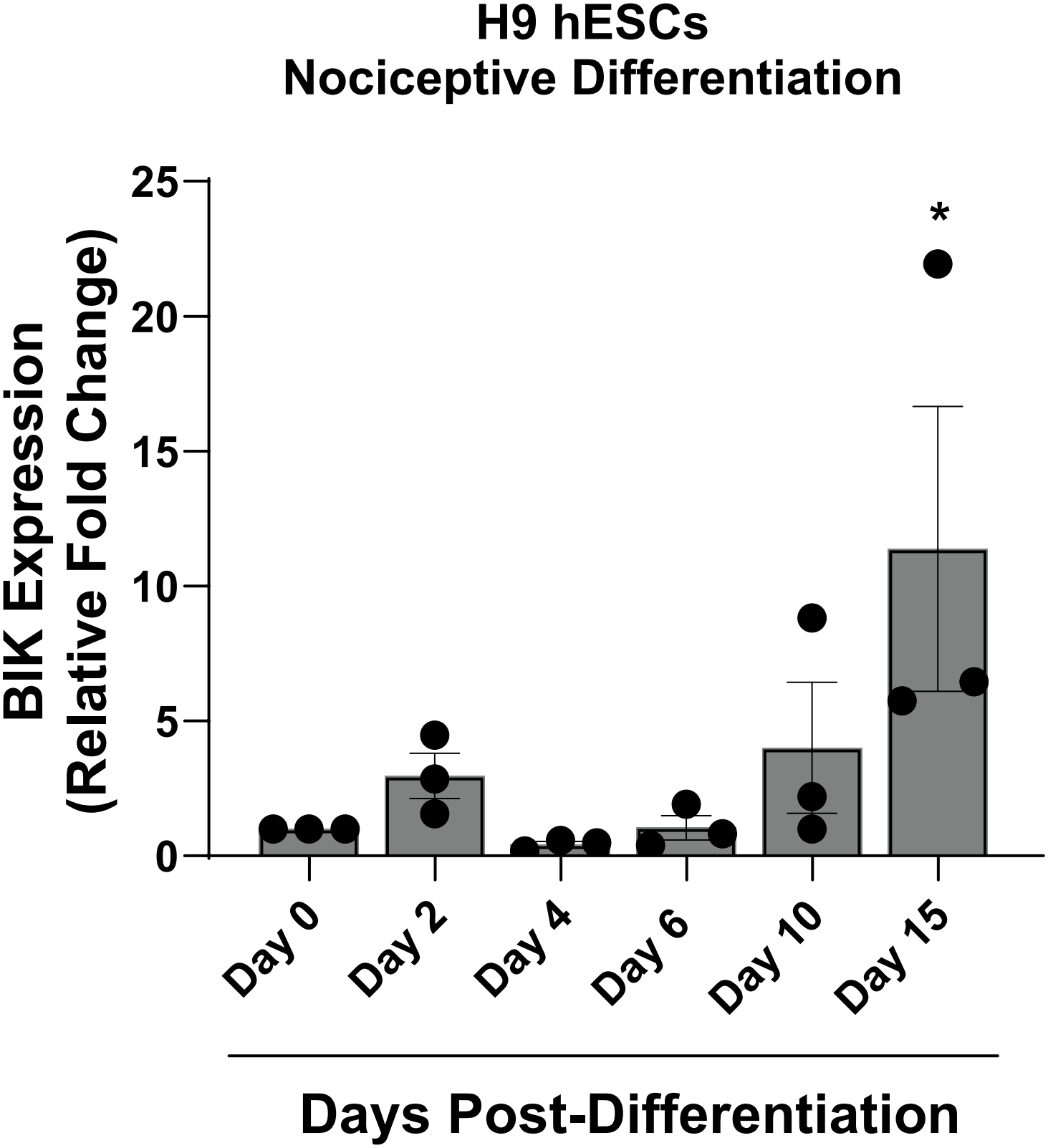
BIK mRNA levels are increased during nociceptor neuron differentiation of H9 hESCs. RT-qPCR of BIK during nociceptive neuronal differentiation of H9 hESCs. Individual data points of N=3 biological replicates with error bars representing standard error of the mean. Fold change relative to Day 0. Statistical differences were examined by one-way ANOVA compared to undifferentiated hESCs. * P ≤ 0.05

**Supplemental Figure 3:**
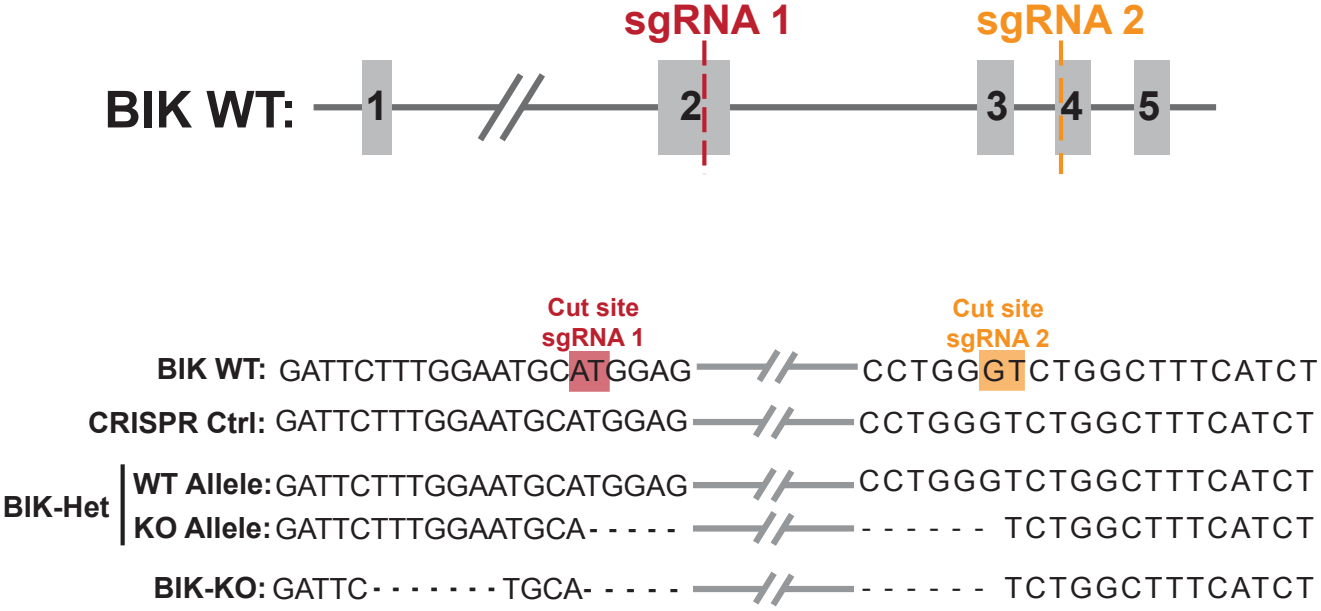
DNA sequencing confirmation of BIK-Het and BIK-KO genotypes. DNA sequencing of WT control (BIK WT), CRISPR control, BIK-Het (both WT and KO allele), and BIK-KO DNA. Cut sites of sgRNA1 and sgRNA 2 are highlighted in the BIK WT sequence. BIK-WT and CRISPR control cells both generated DNA matching the native BIK sequence. BIK-Het cells generated both the native BIK sequence, as well as a short DNA sequence aligning to the sgRNA cut sites. BIK-KO cells generated only the short DNA sequence aligning to the sgRNA cut sites.

**Supplemental Figure 4:**
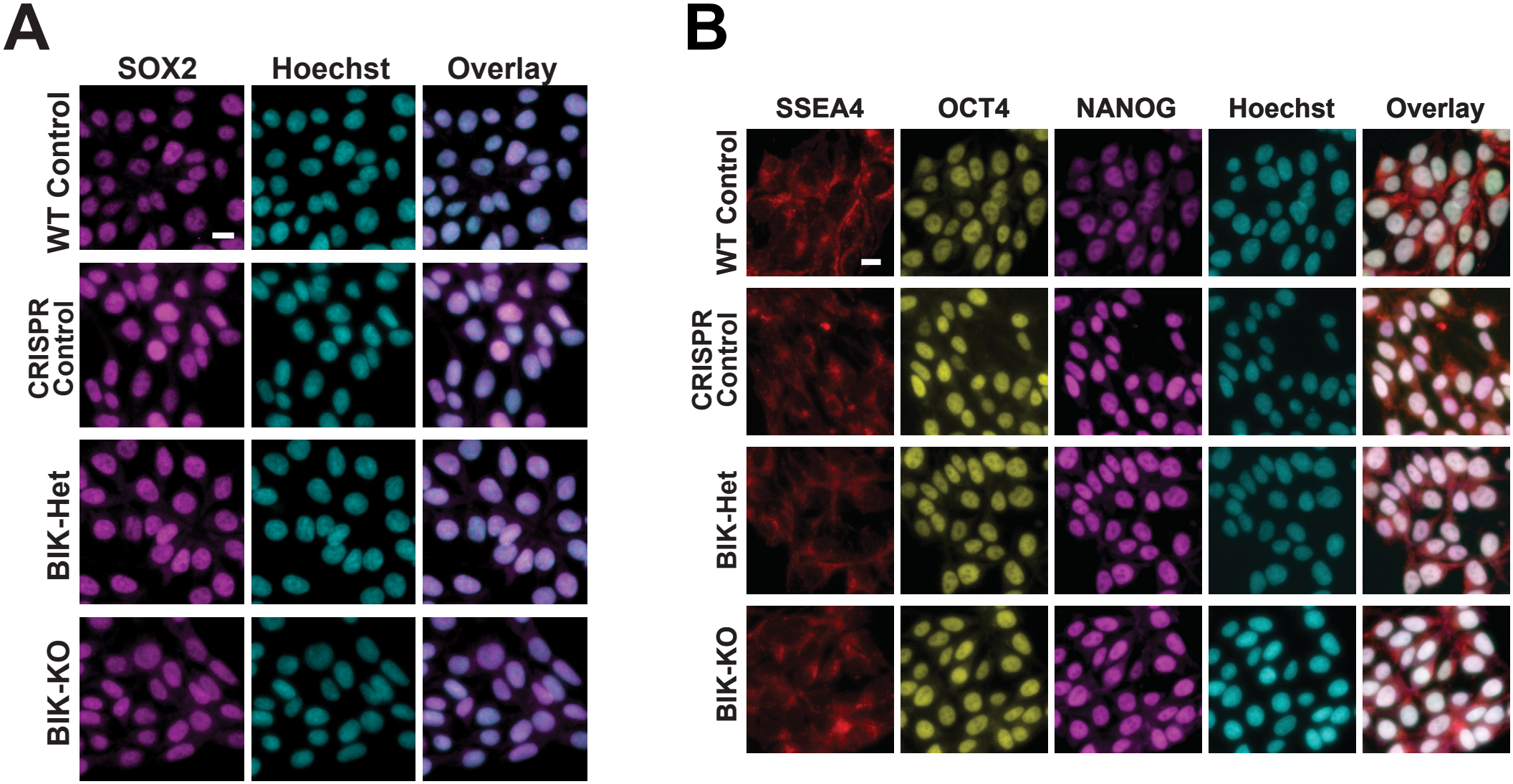
BIK-Het and BIK-KO stem cells retain key pluripotency markers. (A) Representative immunofluorescence images of WT Control, CRISPR Control, BIK-Het, and BIK-KO hESCs stained for SOX2 (Magenta) and Hoechst (Cyan) Scale bar = 10µm (B) Representative immunofluorescence images of WT Control, CRISPR Control, BIK-Het, and BIK-KO hESCs stained for SSEA4 (Red), OCT4 (Yellow), NANOG (Magenta), and Hoechst (Cyan). Scale bar = 10µm.

**Supplemental Figure 5:**
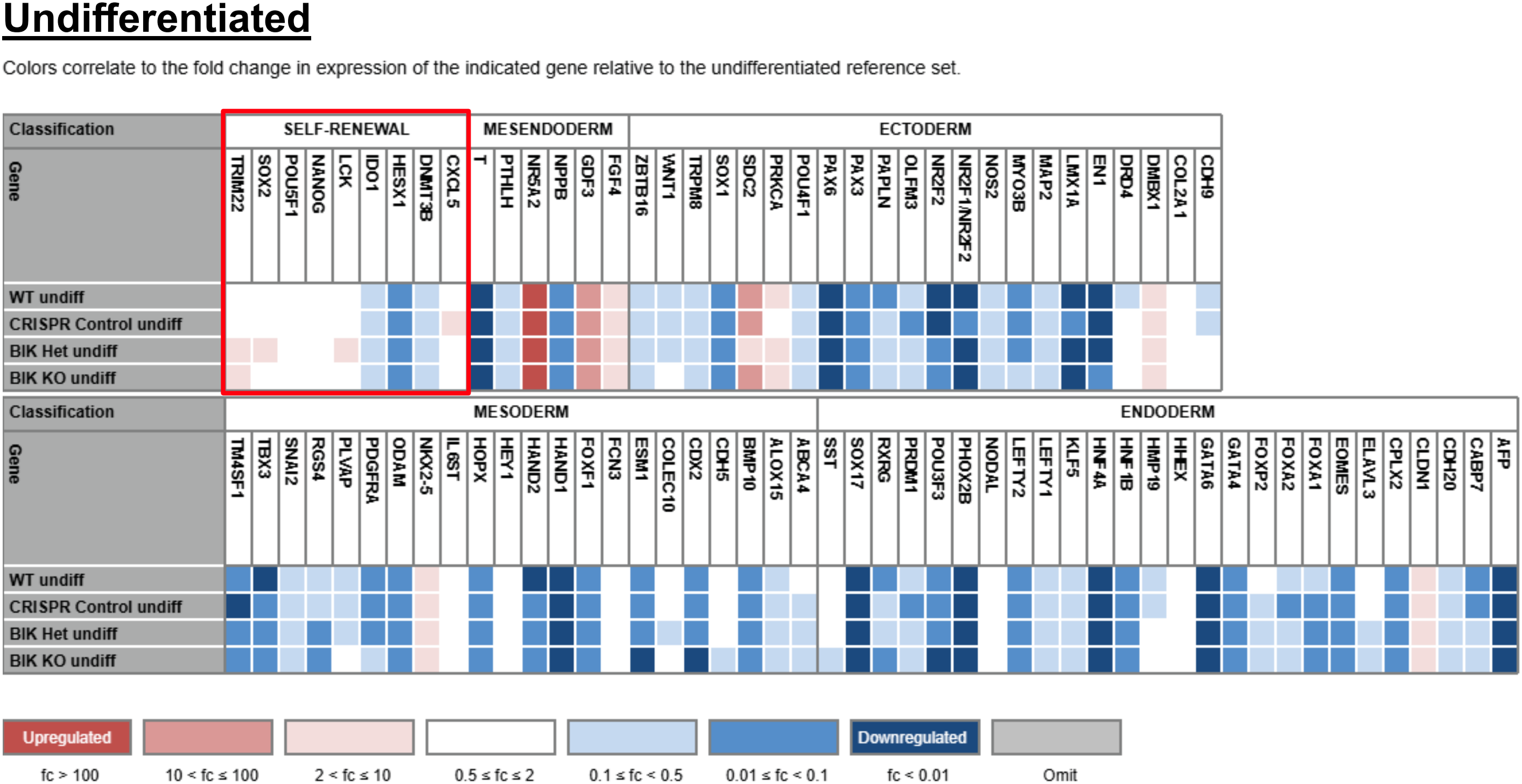
BIK-Het and BIK-KO stem cells retain markers of self-renewal. Trilineage expression panels for Self-Renewal, Mesoderm, Ectoderm, and Endoderm genes in undifferentiated hESCs. Note: downregulation of IDO1, HESX1, and DNMT3B in undifferentiated cells was observed across all lines and is consistent with previously published data from this laboratory ^1^.

**Supplemental Figure 6:**
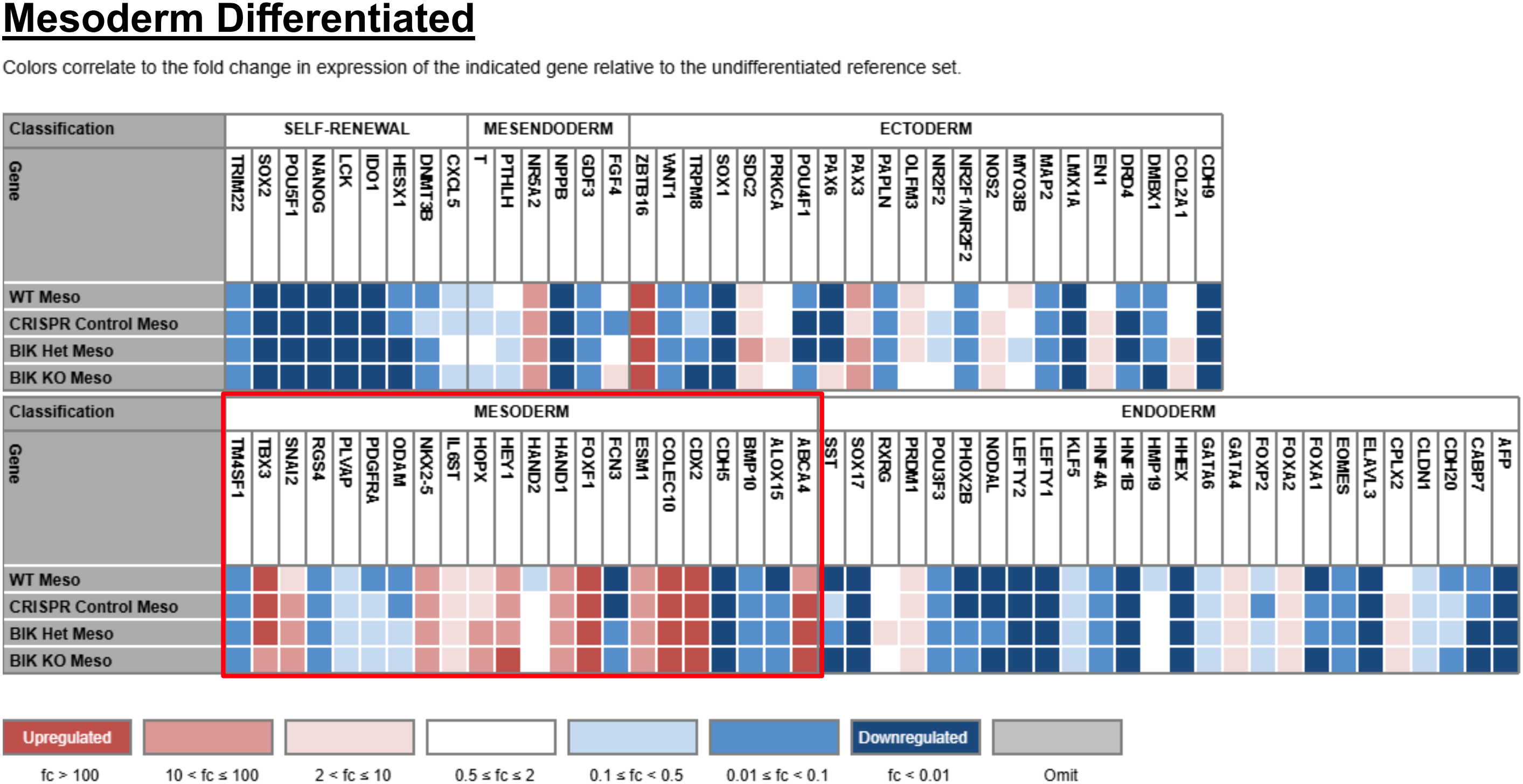
BIK-Het and BIK-KO stem cells display markers of mesoderm differentiation. Trilineage expression panels for Self-Renewal, Mesoderm, Ectoderm, and Endoderm genes in mesoderm differentiated hESCs.

**Supplemental Figure 7:**
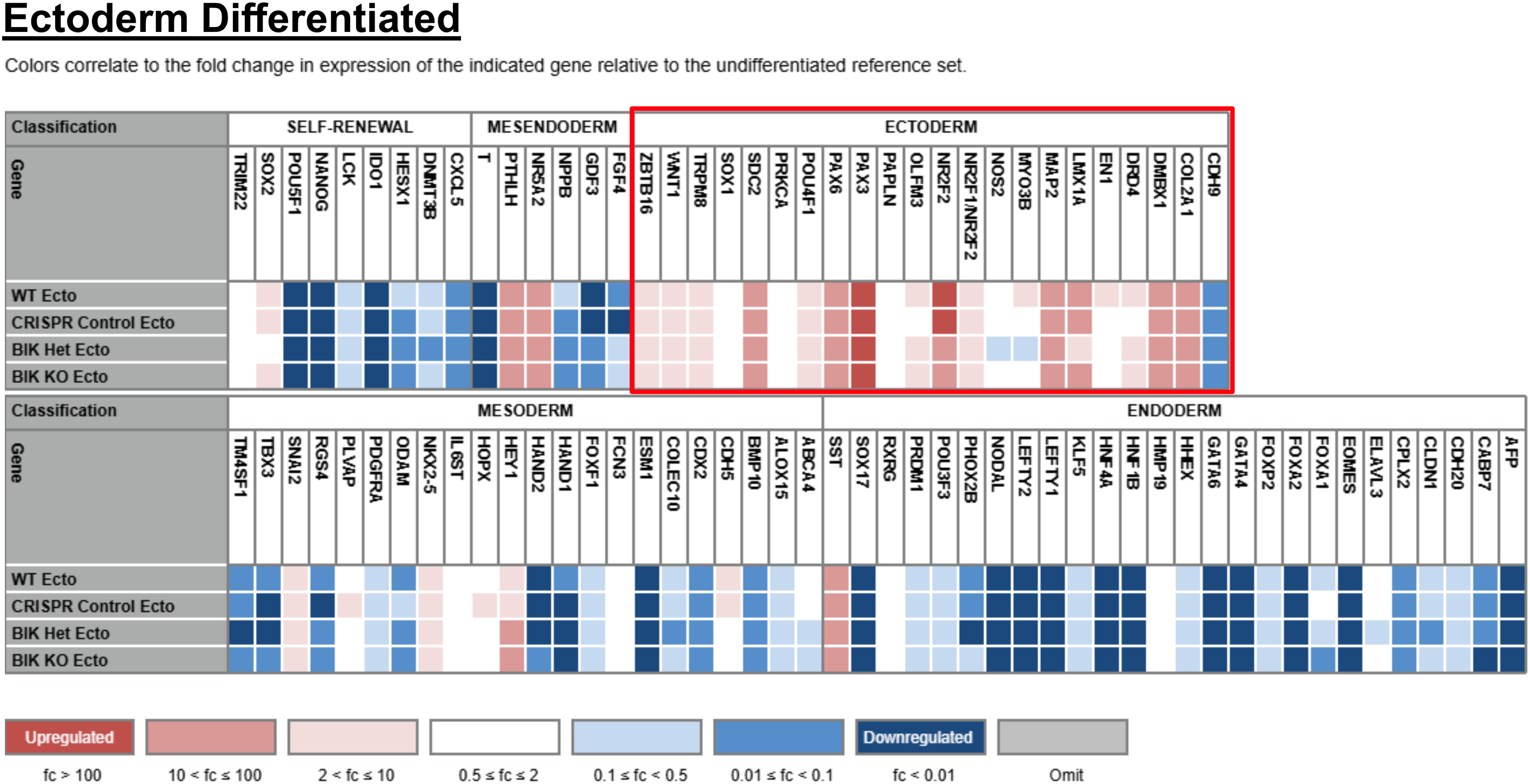
BIK-Het and BIK-KO stem cells display markers of ectoderm differentiation. Trilineage expression panels for Self-Renewal, Mesoderm, Ectoderm, and Endoderm genes in ectoderm differentiated hESCs.

**Supplemental Figure 8:**
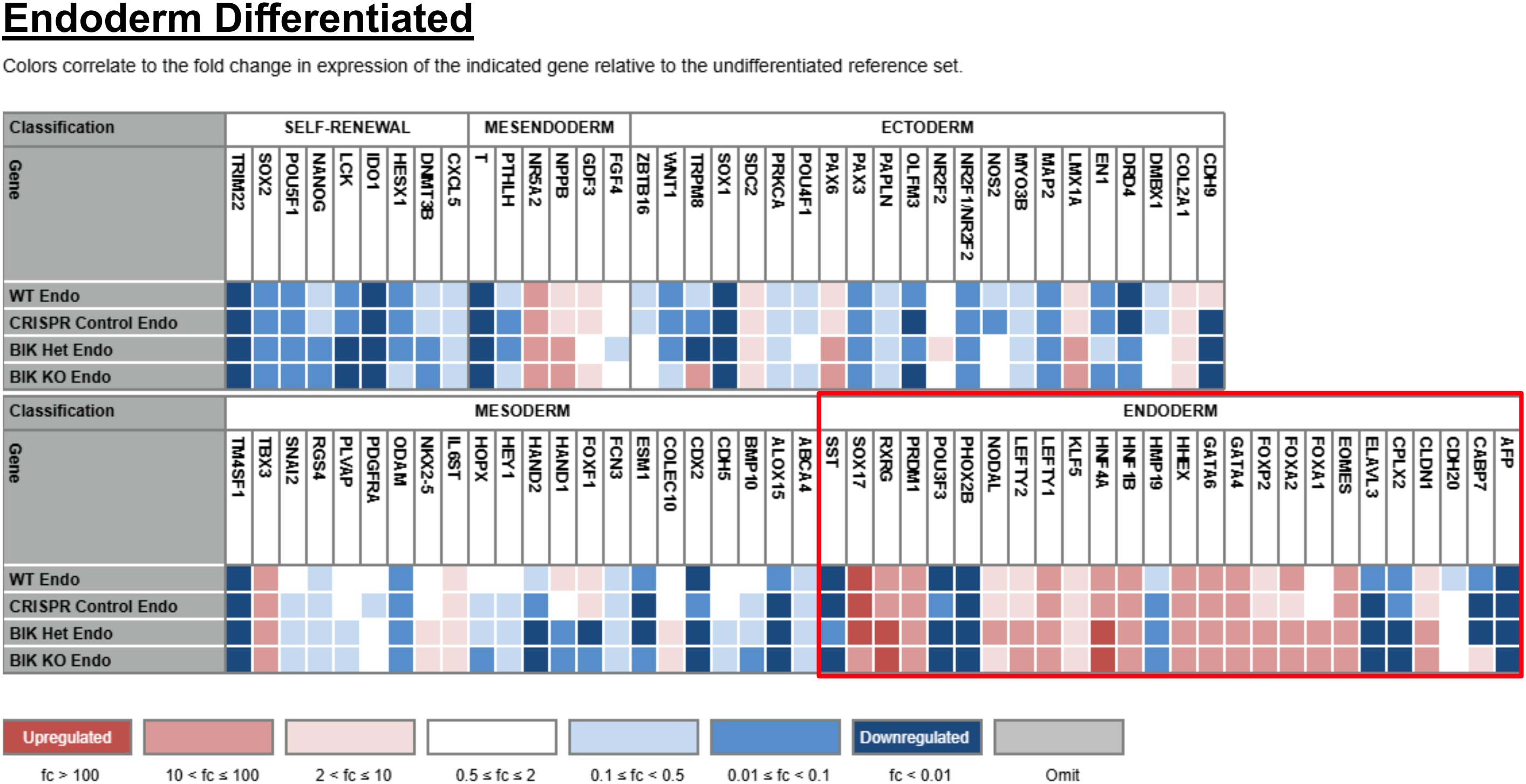
BIK-Het and BIK-KO stem cells display markers of endoderm differentiation. Trilineage expression panels for Self-Renewal, Mesoderm, Ectoderm, and Endoderm genes in endoderm differentiated hESCs.

**Supplemental Figure 9:**
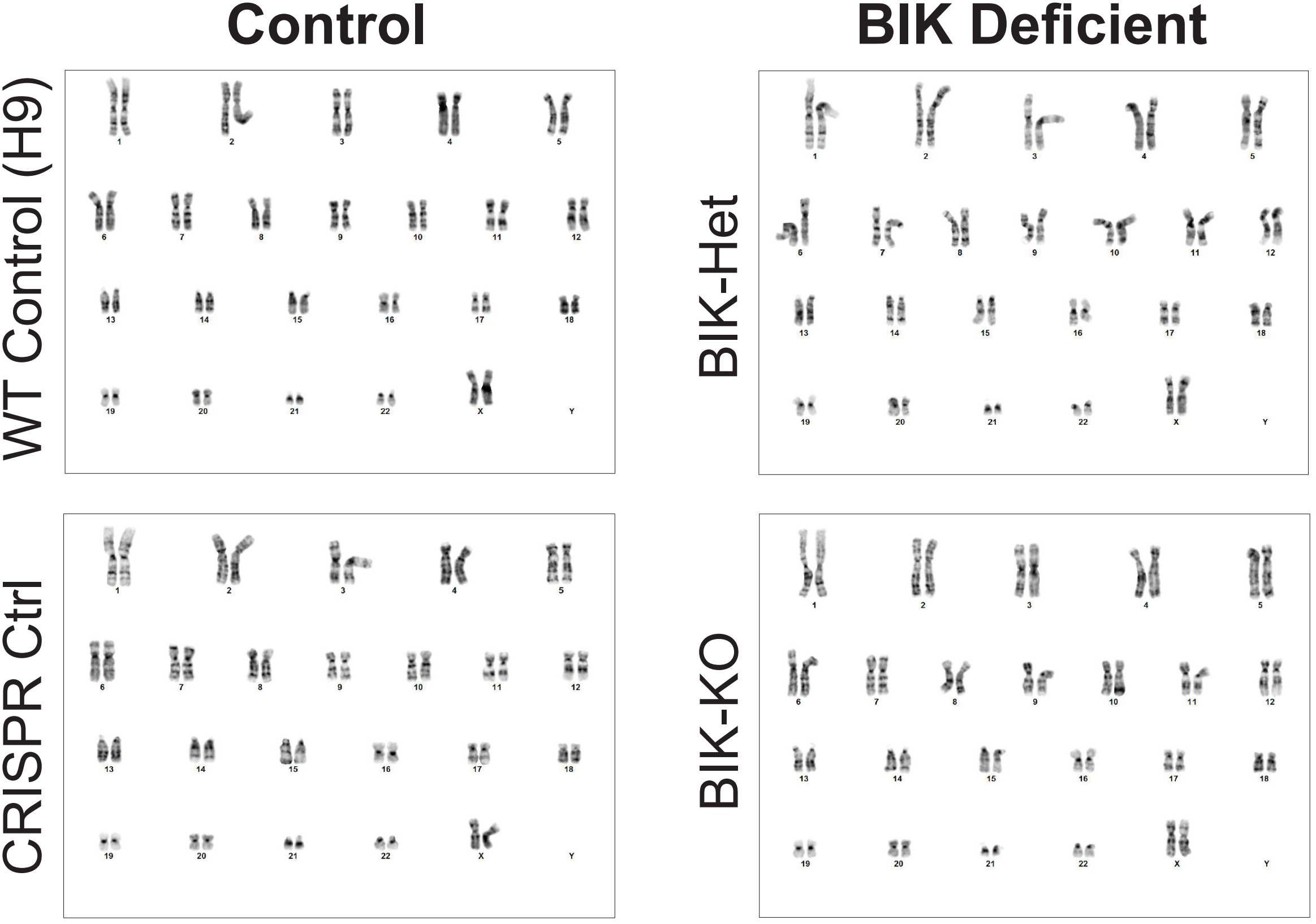
BIK-Het and BIK-KO stem cells do not exhibit chromosomal abnormalities. Karyotyping for WT Control, CRISPR Control, BIK-Het and BIK-KO hESCs.

**Supplemental Figure 10:**
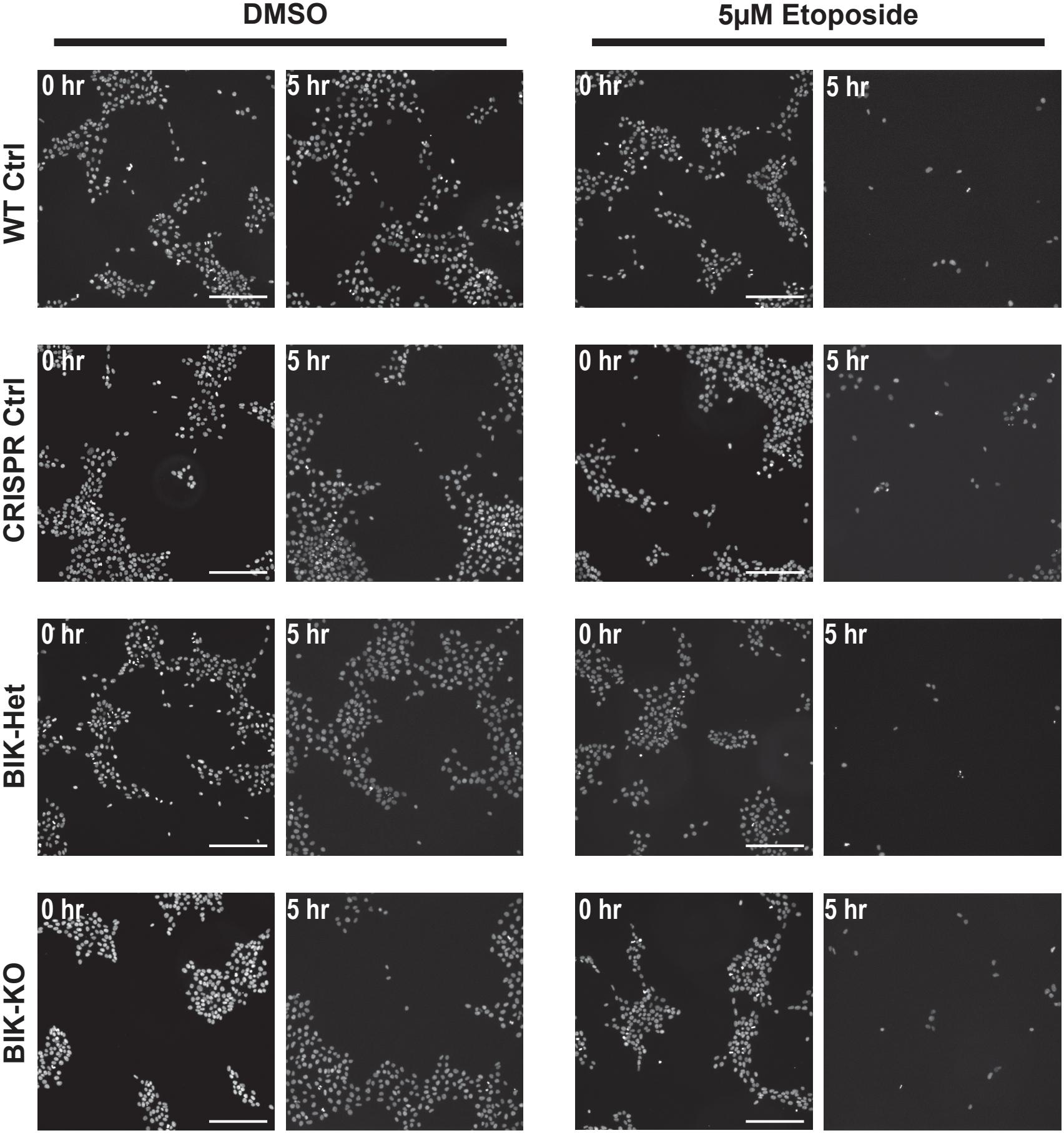
Apoptosis in response to DNA damage is not affected by BIK deficiency. Representative images of nuclei (Hoechst) in WT control, CRISPR control, BIK-Het, and BIK-KO hESCs treated for 5 hours with DMSO or 5µM etoposide. Images are from the same field of view. Scale bar = 100µm.

**Supplemental Figure 11:**
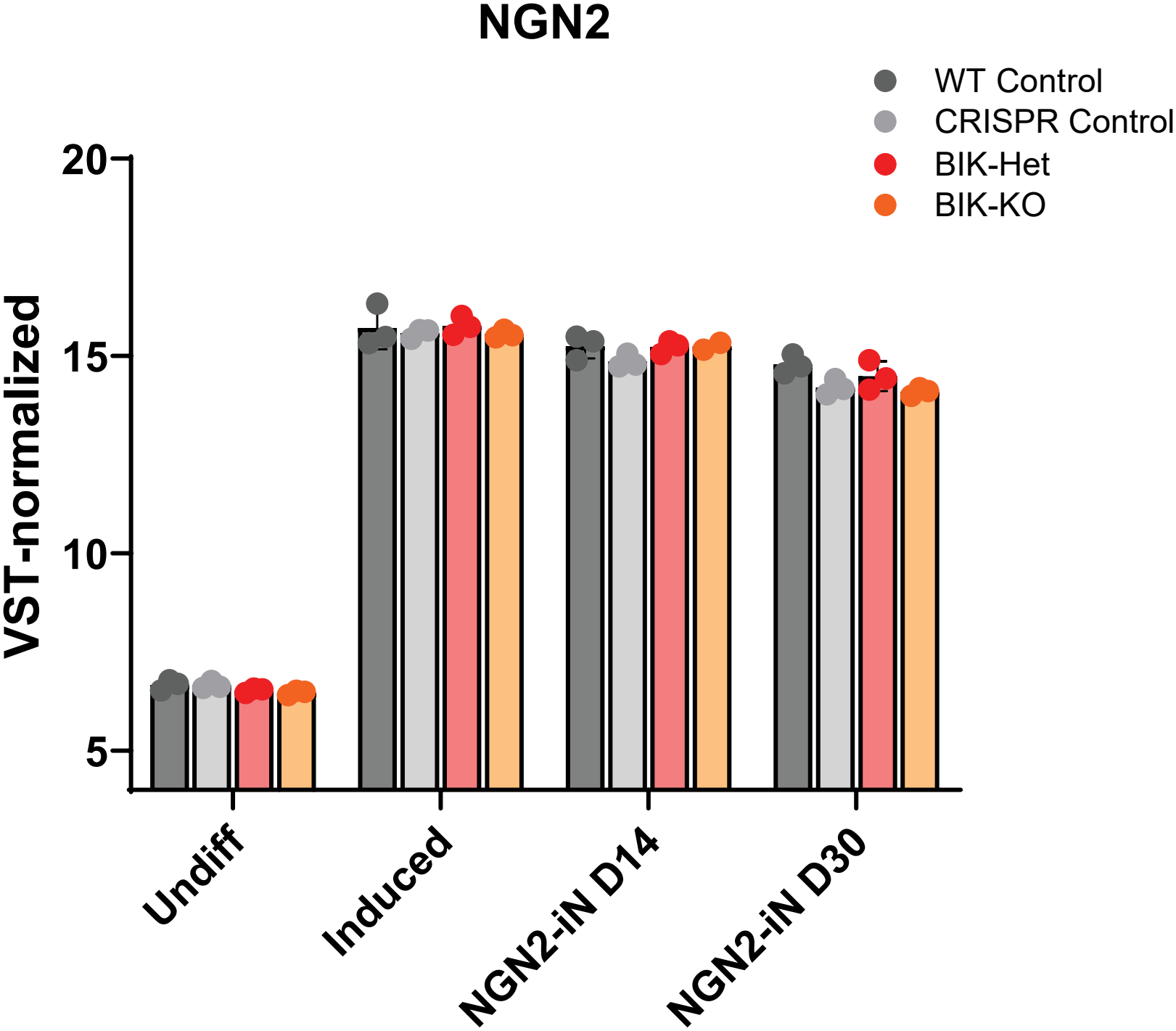
All genotypes induced Neurogenin2 (NGN2) to comparable levels upon doxycycline treatment. Mean neurogenin2 transcript levels in NGN2-inducible WT control, CRISPR control, BIK-Het, and BIK-KO cells, measured by bulk RNA-seq. Values are DESeq2 variance-stabilization isolated from bulk RNA-seq VST normalized matrix, with each dot representing an independent biological replicate. No statistical differences between genotypes at any timepoints, as tested by DESeq2. Error bars represent standard deviation. VST value for zero counts = 4.69.

**Supplemental Figure 12:**
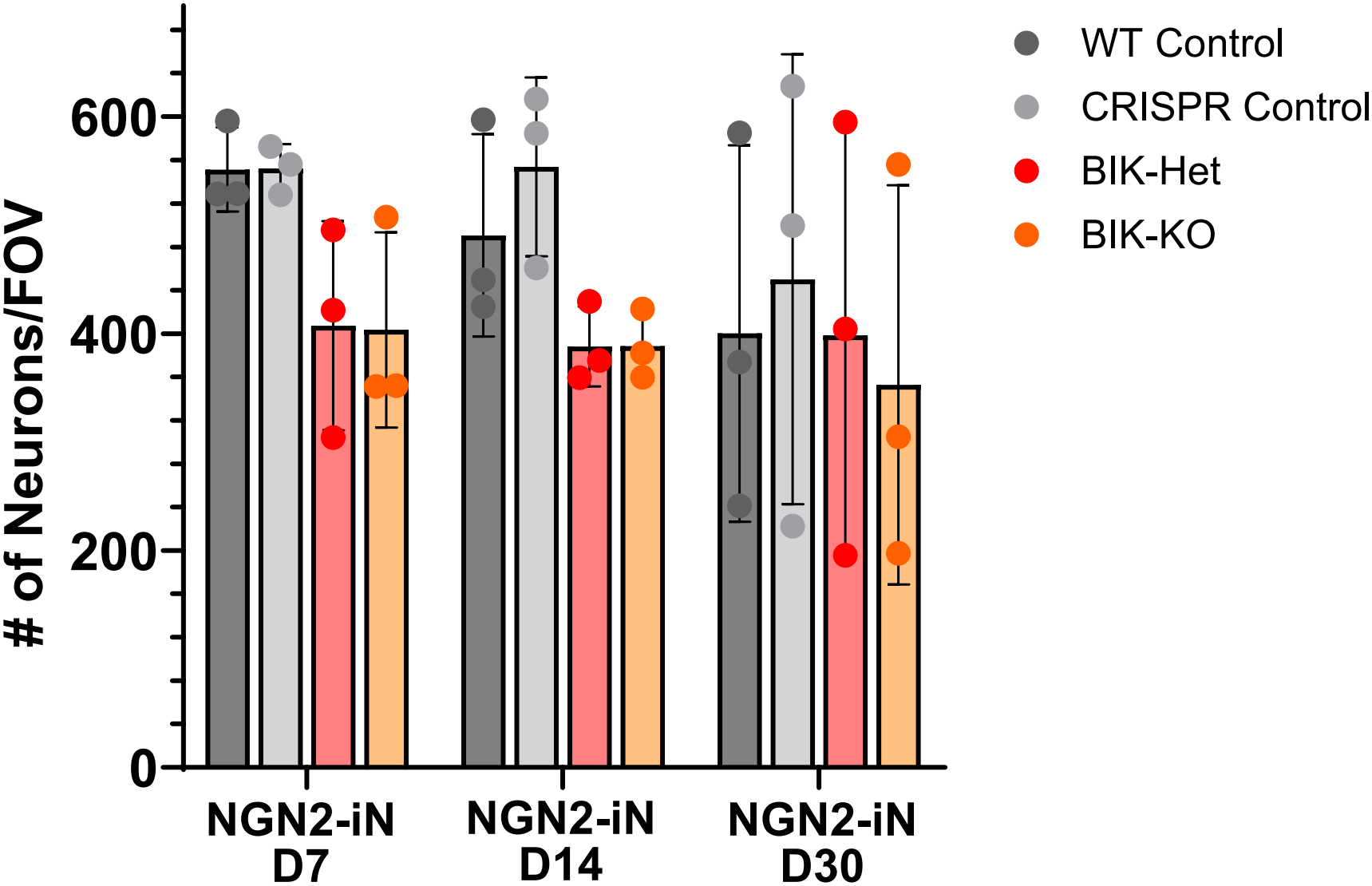
BIK-deficient cells do not have altered differentiation efficiency or increased neuronal death. Total number of neurons (Hoechst+, MAP2+) per field of view (FOV) at NGN2-iN D7, D14, and D30. Individual data points of N=3 biological replicates with error bars representing standard error of the mean. Statistical differences were examined by one-way ANOVA compared to CRISPR controls.

**Supplemental Figure 13:**
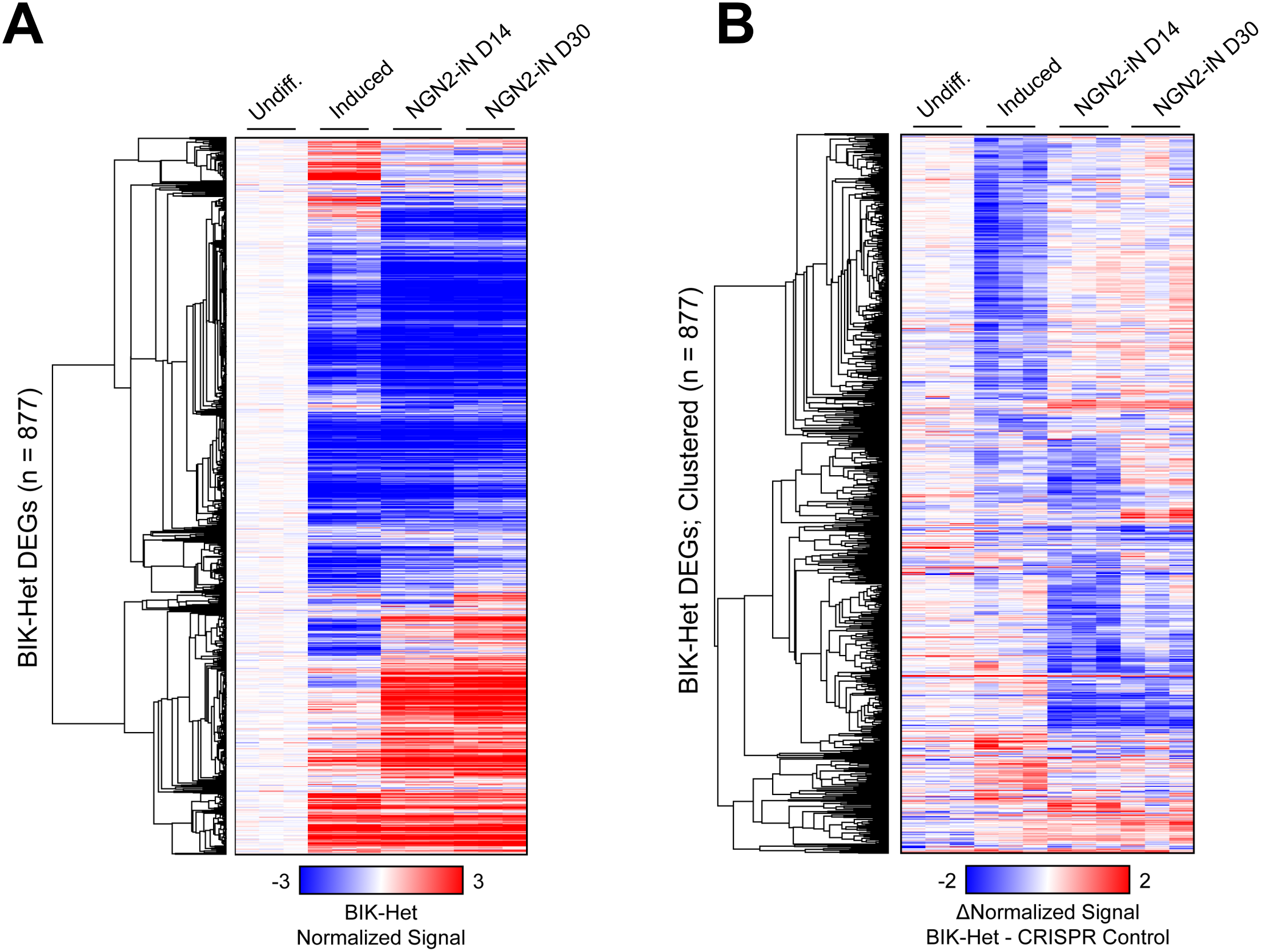
Heterozygous deficiency of BIK causes changes in gene expression. (A) Heatmap of differentially expressed genes (DEGs) in BIK-Het cells across neuronal differentiation at undifferentiated (D-3), Induced (D0), and neuronal day 14 (NGN2-iN D14) and day 30 (NGN2-iN D30) timepoints. N=3 biological replicates. (B) Genes differentially expressed by BIK-Het cells across neuronal differentiation as compared to CRISPR control cells, clustered by expression pattern. N=3 biological replicates.

**Supplemental Figure 14:**
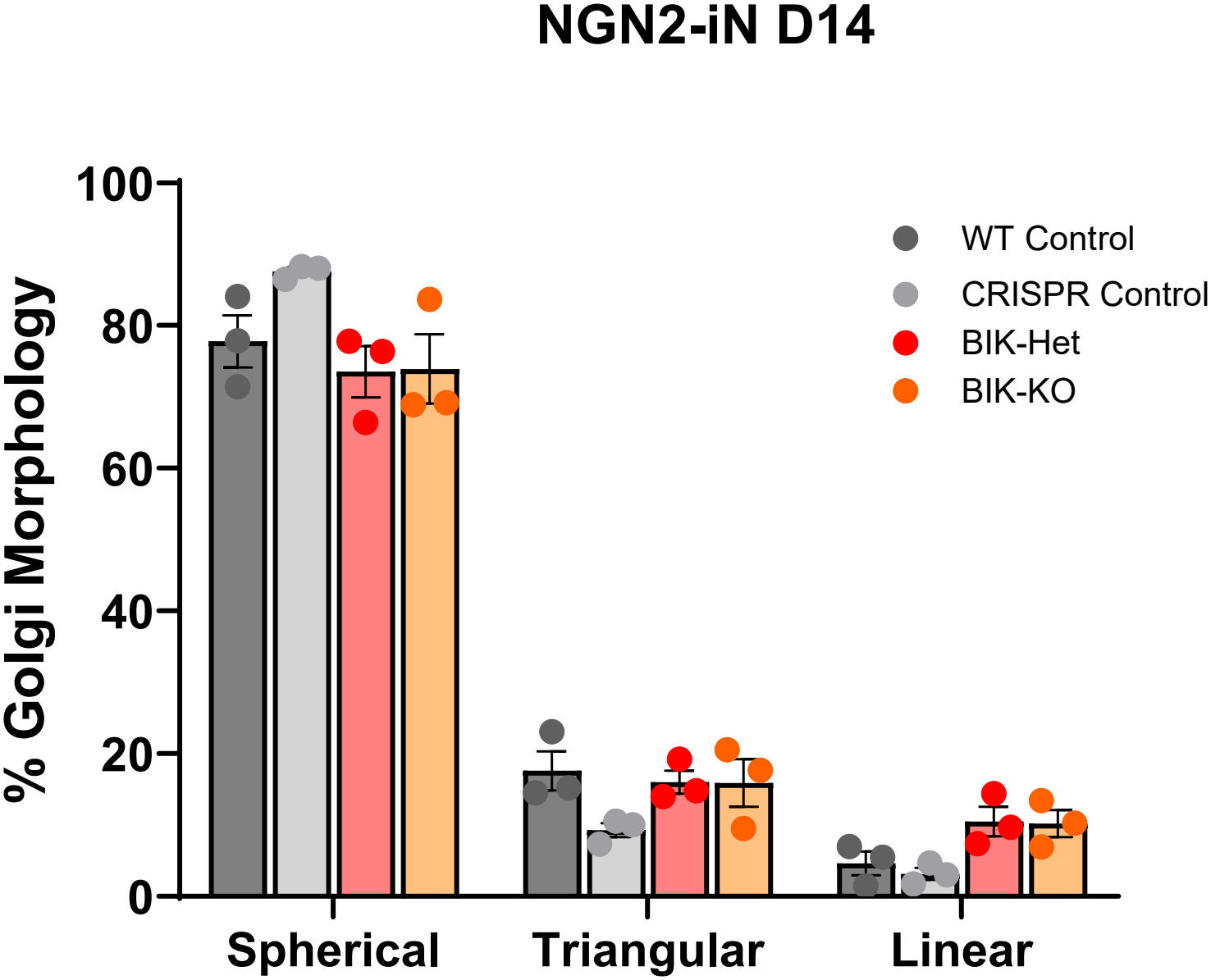
BIK-deficiency alters Golgi morphology in NGN2-iN D14 neurons. Percent of total Golgi within the spherical, triangular, and linear categories at NGN2-iN D14. Individual data points of N=3 biological replicates with error bars representing standard error of the mean. No statistical comparisons were performed.

**Supplemental Figure 15:**
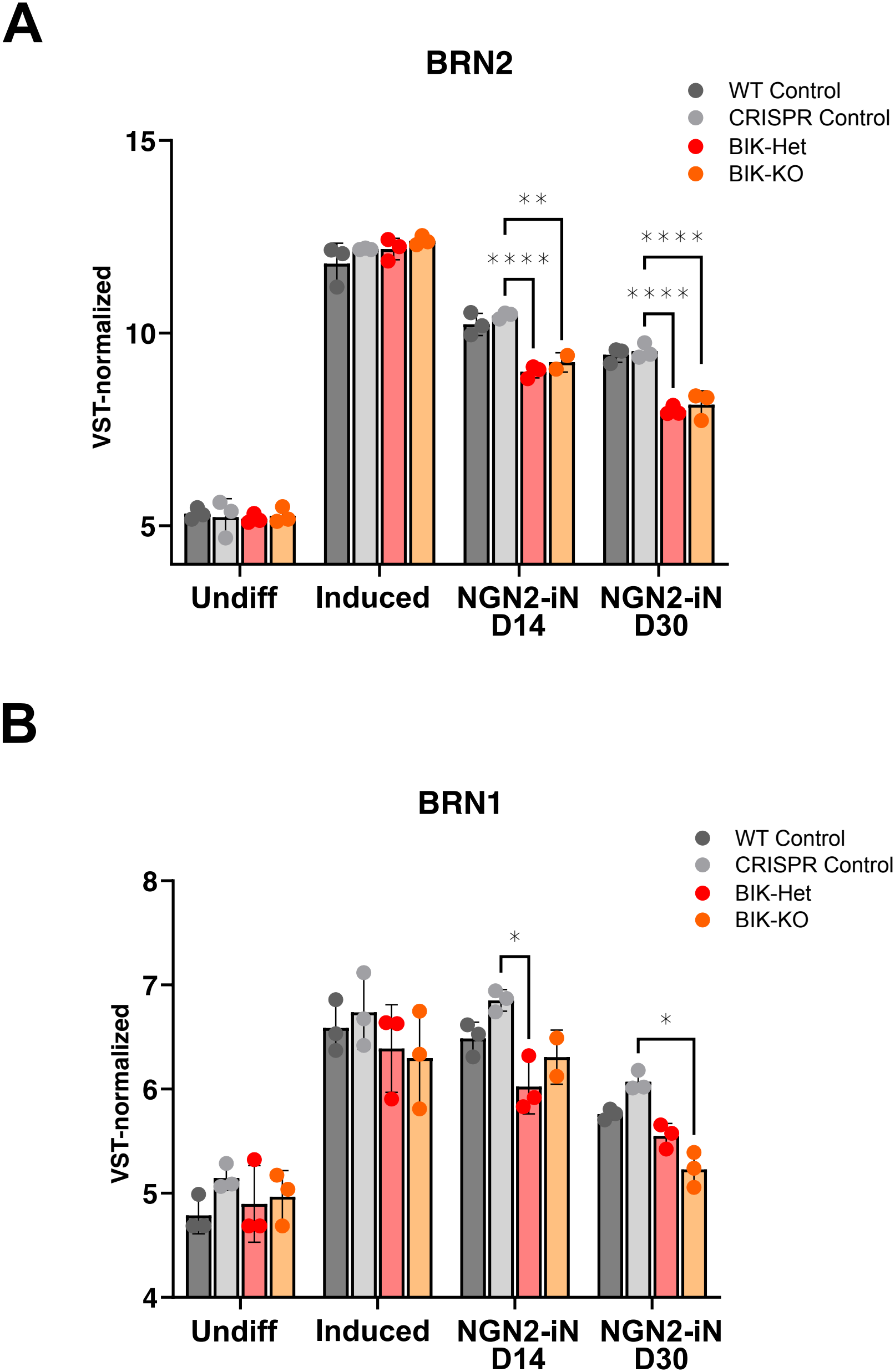
BIK-Het and BIK-KO NGN2-iN display sustained decreased POU3F2 (BRN2). Mean transcript levels of (A) POU3F2 (BRN2) and (B) POU3F3 (BRN1) in WT control, CRISPR control, BIK-Het, and BIK-KO cells during differentiation, measured by bulk RNA-seq. Values are DESeq2 variance-stabilization isolated from bulk RNA-seq VST normalized matrix, with each dot representing an independent biological replicate. Error bars represent standard deviation. VST value for zero counts = 4.69. Statistical differences were examined by ordinary two-way ANOVA. * P ≤ 0.05; ** P ≤ 0.01; **** P ≤ 0.0001.

## Figure Contributions

- **Figure 1:** SR generated the schematic in panel A. RB generated the differentiated cells/timepoint samples. DK generated the data and analysis for panel B and prepared the panel. SR assembled the figure.
- **Figure 2:** SR generated the schematic in panel A. DK generated the DNA gels in panel B and prepared the panel. SR generated the phase images in panel C and prepared the panel. DK generated the cell death quantification in panel D and prepared the panel. SR assembled the figure.
- **Figure 3:** RB generated the differentiated cells/timepoint samples. SR generated the cell tracings in panel A and prepared the panel, and generated the data, analysis, and panels for B and C. SR assembled the figure.
- **Figure 4:** RB prepared the RNA-seq samples, and AH completed the bioinformatic analysis for panels A and B and generated the heatmap panels. SR performed Gene Ontology (GO) analysis, prepared panels C and D, and assembled the figure.
- **Figure 5:** DK performed cellular compartment enrichment and prepared panel A. RB generated the differentiated cells/timepoint samples. SR generated the immunofluorescence images in panel B and prepared the panel. SR generated the data, performed analysis, and prepared panel C. SR assembled the figure.
- **Figure 6:** RB generated the differentiated cells/timepoint samples. SR generated the immunofluorescence images in panel A and prepared the panel. SR generated the data, performed the analysis, and prepared panel B. SR assembled the figure.
- **Supplemental Figure 1:** MCZ generated the differentiated cells/timepoint samples. RB generated the data, performed analysis, and prepared the panel. SR assembled the figure.
- **Supplemental Figure 2:** RB generated the differentiated cells, data, and analysis, and prepared the panel. SR assembled the figure.
- **Supplemental Figure 3:** DK generated the cells and isolated DNA for sequencing. DK prepared the panel and SR assembled the figure.
- **Supplemental Figure 4:** SR generated the samples, acquired the immunofluorescence images, and prepared panels A and B. SR assembled the figure.
- **Supplemental Figure 5:** DK generated the cell samples, performed analysis, and prepared the panel. SR assembled the figure.
- **Supplemental Figure 6:** DK generated the cell samples, performed analysis, and prepared the panel. SR assembled the figure.
- **Supplemental Figure 7:** DK generated the cell samples, performed analysis, and prepared the panel. SR assembled the figure.
- **Supplemental Figure 8:** DK generated the cell samples, performed analysis, and prepared the panel. SR assembled the figure.
- **Supplemental Figure 9:** RB generated the samples for karyotyping and provided the karyotype data. SR prepared the panel and assembled the figure.
- **Supplemental Figure 10:** DK generated the samples and prepared the panel. SR assembled the figure.
- **Supplemental Figure 11:** RB prepared the RNA-seq samples, and AH processed the RNA-seq dataset. SR performed the data extraction/analysis, prepared the panel, and assembled the figure.
- **Supplemental Figure 12:** RB generated the differentiated cells/timepoint samples. SR generated the data, performed analysis, and prepared the panel. SR assembled the figure.
- **Supplemental Figure 13:** RB prepared the RNA-seq samples, and AH completed the bioinformatic analysis for panels A and B and generated the heatmap panels. SR assembled the figure.
- **Supplemental Figure 14:** RB generated the differentiated cells/timepoint samples. SR generated the data, performed analysis, and prepared the panel. SR assembled the figure.
- **Supplemental Figure 15:** RB prepared the RNA-seq samples, and AH processed the RNA-seq dataset. SR performed the data extraction/analysis, prepared the panel, and assembled the figure.

## References

1. Basundra R, Kapoor S, Hollville E, Kiapour N, Beltran Lopez A, Marie Melchiorre N, et al. Constitutive High Expression of NOXA Sensitizes Human Embryonic Stem Cells for Rapid Cell Death. Stem Cells 2022, 40(1): 49–58.

2. Dumitru R, Gama V, Fagan BM, Bower Jacquelyn J, Swahari V, Pevny Larysa H, et al. Human Embryonic Stem Cells Have Constitutively Active Bax at the Golgi and Are Primed to Undergo Rapid Apoptosis. Mol Cell 2012, 46: 573–583.

3. Grandela C, Pera MF, Wolvetang EJ. p53 is required for etoposide-induced apoptosis of human embryonic stem cells. Stem Cell Res 2007, 1(2): 116–128.

4. Liu JC, Guan X, Ryan JA, Rivera AG, Mock C, Agrawal V, et al. High mitochondrial priming sensitizes hESCs to DNA-damage-induced apoptosis. Cell Stem Cell 2013, 13(4): 483–491.

5. Qin H, Yu T, Qing T, Liu Y, Zhao Y, Cai J, et al. Regulation of Apoptosis and Differentiation by p53 in Human Embryonic Stem Cells*. Journal of Biological Chemistry 2007, 282(8): 5842–5852.

6. Hollville E, Romero SE, Deshmukh M. Apoptotic cell death regulation in neurons. FEBS J 2019, 286: 3276–3298.

7. Wright KM, Smith MI, Farrag L, Deshmukh M. Chromatin modification of Apaf-1 restricts the apoptotic pathway in mature neurons. J Cell Biol 2007, 179(5): 825–832.

8. Kole AJ, Annis RP, Deshmukh M. Mature neurons: equipped for survival. Cell Death Dis 2013, 4: e689.

9. Wilkens R, Hoffrichter A, Kleinsimlinghaus K, Bohl B, Haag C, Lehmann N, et al. Diverse maturity-dependent and complementary anti-apoptotic brakes safeguard human iPSC-derived neurons from cell death. Cell Death Dis 2022, 13(10): 887.

10. Sarosiek KA, Fraser C, Muthalagu N, Bhola PD, Chang W, McBrayer SK, et al. Developmental Regulation of Mitochondrial Apoptosis by c-Myc Governs Age- and Tissue-Specific Sensitivity to Cancer Therapeutics. Cancer Cell 2017, 31(1): 142–156.

11. Lindsten T, Ross AJ, King A, Zong WX, Rathmell JC, Shiels HA, et al. The combined functions of proapoptotic Bcl-2 family members bak and bax are essential for normal development of multiple tissues. Mol Cell 2000, 6(6): 1389–1399.

12. Jakobson M, Lintulahti A, Arumae U. mRNA for N-Bak, a neuron-specific BH3-only splice isoform of Bak, escapes nonsense-mediated decay and is translationally repressed in the neurons. Cell Death Dis 2012, 3: e269.

13. Jakobson M, Jakobson M, Llano O, Palgi J, Arumae U. Multiple mechanisms repress N-Bak mRNA translation in the healthy and apoptotic neurons. Cell Death Dis 2013, 4: e777.

14. Uo T, Kinoshita Y, Morrison RS. Neurons exclusively express N-Bak, a BH3 domain-only Bak isoform that promotes neuronal apoptosis. J Biol Chem 2005, 280(10): 9065–9073.

15. Lin L, Zhang M, Stoilov P, Chen L, Zheng S. Developmental Attenuation of Neuronal Apoptosis by Neural-Specific Splicing of Bak1 Microexon. Neuron 2020, 107(6): 1180–1196.e1188.

16. Fogarty LC, Flemmer RT, Geizer BA, Licursi M, Karunanithy A, Opferman JT, et al. Mcl-1 and Bcl-xL are essential for survival of the developing nervous system. Cell Death Differ 2019, 26(8): 1501–1515.

17. Fogarty LC, Song B, Suppiah Y, Hasan SMM, Martin HC, Hogan SE, et al. Bcl-xL dependency coincides with the onset of neurogenesis in the developing mammalian spinal cord. Mol Cell Neurosci 2016, 77: 34–46.

18. Nakamura A, Swahari V, Plestant C, Smith I, McCoy E, Smith S, et al. Bcl-xL Is Essential for the Survival and Function of Differentiated Neurons in the Cortex That Control Complex Behaviors. J Neurosci 2016, 36(20): 5448–5461.

19. Middleton G, Wyatt S, Ninkina N, Davies AM. Reciprocal developmental changes in the roles of Bcl-w and Bcl-x(L) in regulating sensory neuron survival. Development 2001, 128(3): 447–457.

20. Hamnér S, Skoglösa Y, Lindholm D. Differential expression of bcl-w and bcl-x messenger RNA in the developing and adult rat nervous system. Neuroscience 1999, 91(2): 673–684.

21. Hyman BT, Yuan J. Apoptotic and non-apoptotic roles of caspases in neuronal physiology and pathophysiology. Nat Rev Neurosci 2012, 13(6): 395–406.

22. Hollville E, Deshmukh M. Physiological functions of non-apoptotic caspase activity in the nervous system. Semin Cell Dev Biol 2018, 82: 127–136.

23. Gross A, Katz SG. Non-apoptotic functions of BCL-2 family proteins. Cell Death Differ 2017, 24(8): 1348–1358.

24. Galluzzi L, Kepp O, Trojel-Hansen C, Kroemer G. Non-apoptotic functions of apoptosis-regulatory proteins. EMBO Rep 2012, 13(4): 322–330.

25. Rasmussen ML, Kline LA, Park KP, Ortolano NA, Romero-Morales AI, Anthony CC, et al. A Non-apoptotic Function of MCL-1 in Promoting Pluripotency and Modulating Mitochondrial Dynamics in Stem Cells. Stem Cell Rep 2018, 10(3): 684–692.

26. Hanna MR, Costanzo J, Yarbrough M, Gil M, Murrow M, Gama V. Pharmacological inhibition of MCL-1 disrupts mitochondrial cristae and depletes the human neural progenitor cell pool. Journal of Cell Science 2026, 139(19).

27. Karbowski M, Norris KL, Cleland MM, Jeong S-Y, Youle RJ. Role of Bax and Bak in mitochondrial morphogenesis. Nature 2006, 443(7112): 658–662.

28. Brooks C, Wei Q, Feng L, Dong G, Tao Y, Mei L, et al. Bak regulates mitochondrial morphology and pathology during apoptosis by interacting with mitofusins. Proc Natl Acad Sci U S A 2007, 104(28): 11649–11654.

29. Vogler M, Braun Y, Smith VM, Westhoff M-A, Pereira RS, Pieper NM, et al. The BCL2 family: from apoptosis mechanisms to new advances in targeted therapy. Signal Transduction and Targeted Therapy 2025, 10(1): 91.

30. Morris JL, Gillet G, Prudent J, Popgeorgiev N. Bcl-2 Family of Proteins in the Control of Mitochondrial Calcium Signalling: An Old Chap with New Roles. Int J Mol Sci 2021, 22(7).

31. Pinton P, Rizzuto R. Bcl-2 and Ca2+ homeostasis in the endoplasmic reticulum. Cell Death Differ 2006, 13(8): 1409–1418.

32. Madden DT, Davila-Kruger D, Melov S, Bredesen DE. Human embryonic stem cells express elevated levels of multiple pro-apoptotic BCL-2 family members. PLoS One 2011, 6(12): e28530.

33. Shimohama S, Fujimoto S, Sumida Y, Tanino H. Differential expression of rat brain bcl-2 family proteins in development and aging. Biochem Biophys Res Commun 1998, 252(1): 92–96.

34. Krajewska M, Mai JK, Zapata JM, Ashwell KW, Schendel SL, Reed JC, et al. Dynamics of expression of apoptosis-regulatory proteins Bid, Bcl-2, Bcl-X, Bax and Bak during development of murine nervous system. Cell Death Differ 2002, 9(2): 145–157.

35. Madden SD, Donovan M, Cotter TG. Key apoptosis regulating proteins are down-regulated during postnatal tissue development. Int J Dev Biol 2007, 51(5): 415–423.

36. Saha A, Saleem S, Kumar PR, Biswas SC. BH3-only proteins Puma and Beclin1 regulate autophagic death in neurons in response to Amyloid-β. Cell Death Discov 2021, 7(1): 356.

37. Pattingre S, Tassa A, Qu X, Garuti R, Liang XH, Mizushima N, et al. Bcl-2 antiapoptotic proteins inhibit Beclin 1-dependent autophagy. Cell 2005, 122(6): 927–939.

38. Shroff EH, Snyder CM, Budinger GR, Jain M, Chew TL, Khuon S, et al. BH3 peptides induce mitochondrial fission and cell death independent of BAX/BAK. PLoS One 2009, 4(5): e5646.

39. Annis RP, Swahari V, Nakamura A, Xie AX, Hammond SM, Deshmukh M. Mature neurons dynamically restrict apoptosis via redundant premitochondrial brakes. FEBS J 2016, 283: 4569–4582.

40. Kole AJ, Swahari V, Hammond SM, Deshmukh M. miR-29b is activated during neuronal maturation and targets BH3-only genes to restrict apoptosis. Genes Dev 2011, 25(2): 125–130.

41. Dehkordi MH, Munn RGK, Fearnhead HO. Non-Canonical Roles of Apoptotic Caspases in the Nervous System. Front Cell Dev Biol 2022, 10: 840023.

42. Zhang Y, Pak C, Han Y, Ahlenius H, Zhang Z, Chanda S, et al. Rapid Single-Step Induction of Functional Neurons from Human Pluripotent Stem Cells. Neuron 2013, 78(5): 785–798.

43. Zanellati MC, Coman Z, Bhowmik D, Hsu CH, Basundra R, Rhoads SN, et al. Organelle communication networks rewire to support lipid metabolism Figure 4B bioRxiv 2026.

44. Sholl DA. Dendritic organization in the neurons of the visual and motor cortices of the cat. J Anat 1953, 87(4): 387–406.

45. Nakagawa N. The neuronal Golgi in neural circuit formation and reorganization. Front Neural Circuits 2024, 18: 1504422.

46. Ori-McKenney KM, Jan LY, Jan YN. Golgi outposts shape dendrite morphology by functioning as sites of acentrosomal microtubule nucleation in neurons. Neuron 2012, 76(5): 921–930.

47. Subkhangulova A, Mikhaylova M. The Golgi apparatus: adaptations to neuronal shape and functions. EMBO J 2026, 45(2): 358–373.

48. Wang J, Daniszewski M, Hao MM, Hernández D, Pébay A, Gleeson PA, et al. Organelle mapping in dendrites of human iPSC-derived neurons reveals dynamic functional dendritic Golgi structures. Cell Rep 2023, 42(7): 112709.

49. Barão S, Xu Y, Llongueras JP, Vistein R, Goff L, Nielsen KJ, et al. Conserved transcriptional regulation by BRN1 and BRN2 in neocortical progenitors drives mammalian neural specification and neocortical expansion. Nat Commun 2024, 15(1): 8043.

50. Dominguez MH, Ayoub AE, Rakic P. POU-III transcription factors (Brn1, Brn2, and Oct6) influence neurogenesis, molecular identity, and migratory destination of upper-layer cells of the cerebral cortex. Cereb Cortex 2013, 23(11): 2632–2643.

51. Ohnuma S, Harris WA. Neurogenesis and the cell cycle. Neuron 2003, 40(2): 199–208.

52. Hardwick LJ, Ali FR, Azzarelli R, Philpott A. Cell cycle regulation of proliferation versus differentiation in the central nervous system. Cell Tissue Res 2015, 359(1): 187–200.

53. Pauklin S, Vallier L. The cell-cycle state of stem cells determines cell fate propensity. Cell 2013, 155(1): 135–147.

54. Lim S, Bhinge A, Bragado Alonso S, Aksoy I, Aprea J, Cheok CF, et al. Cyclin-Dependent Kinase-Dependent Phosphorylation of Sox2 at Serine 39 Regulates Neurogenesis. Mol Cell Biol 2017, 37(16).

55. Lukaszewicz AI, Anderson DJ. Cyclin D1 promotes neurogenesis in the developing spinal cord in a cell cycle-independent manner. Proc Natl Acad Sci U S A 2011, 108(28): 11632–11637.

56. Pauklin S, Madrigal P, Bertero A, Vallier L. Initiation of stem cell differentiation involves cell cycle-dependent regulation of developmental genes by Cyclin D. Genes Dev 2016, 30(4): 421–433.

57. Odajima J, Wills ZP, Ndassa YM, Terunuma M, Kretschmannova K, Deeb TZ, et al. Cyclin E constrains Cdk5 activity to regulate synaptic plasticity and memory formation. Dev Cell 2011, 21(4): 655–668.

58. Park M, Watanabe S, Poon VY, Ou CY, Jorgensen EM, Shen K. CYY-1/cyclin Y and CDK-5 differentially regulate synapse elimination and formation for rewiring neural circuits. Neuron 2011, 70(4): 742–757.

59. Alzrigat M, Mahmoud L, Topçu AN, Valenti M, Zhang L, Veen P, et al. CDK2 inhibition promotes neuronal differentiation in neuroblastoma. Scientific Reports 2026, 16(1): 5255.

60. Cicero S, Herrup K. Cyclin-dependent kinase 5 is essential for neuronal cell cycle arrest and differentiation. J Neurosci 2005, 25(42): 9658–9668.

61. Kranenburg O, Scharnhorst V, Van der Eb AJ, Zantema A. Inhibition of cyclin-dependent kinase activity triggers neuronal differentiation of mouse neuroblastoma cells. J Cell Biol 1995, 131(1): 227–234.

62. Sugitani Y, Nakai S, Minowa O, Nishi M, Jishage K, Kawano H, et al. Brn-1 and Brn-2 share crucial roles in the production and positioning of mouse neocortical neurons. Genes Dev 2002, 16(14): 1760–1765.

63. Zhu X, Guo Y, Chu C, Liu D, Duan K, Yin Y, et al. BRN2 as a key gene drives the early primate telencephalon development. Sci Adv 2022, 8(9): eabl7263.

64. Germain M, Mathai JP, Shore GC. BH-3-only BIK functions at the endoplasmic reticulum to stimulate cytochrome c release from mitochondria. J Biol Chem 2002, 277(20): 18053–18060.

65. Mathai JP, Germain M, Marcellus RC, Shore GC. Induction and endoplasmic reticulum location of BIK/NBK in response to apoptotic signaling by E1A and p53. Oncogene 2002, 21(16): 2534–2544.

66. Osterlund EJ, Hirmiz N, Nguyen D, Pemberton JM, Fang Q, Andrews DW. Endoplasmic reticulum protein BIK binds to and inhibits mitochondria-localized antiapoptotic proteins. J Biol Chem 2023, 299(2): 102863.

67. Zhao X, Wang L, Sun Y, Ye L, Lu J, Yuan Y, et al. The endoplasmic reticulum (ER)-target protein Bik induces Hep3B cells apoptosis by the depletion of the ER Ca2+ stores. Mol Cell Biochem 2008, 312(1-2): 33–38.

68. Erika Lara Flores AQ, Luke Reilly, Marianita Santiana, Michael Ward, Mark Cookson iNDI Transcription Factor-NGN2 differentiation of human iPSC into cortical neurons Version 2. protocols.io 2023 [cited]Available from: https://www.protocols.io/view/indi-transcription-factor-ngn2-differentiation-of-8epv5zyn5v1b/v1

69. Chambers SM, Qi Y, Mica Y, Lee G, Zhang XJ, Niu L, et al. Combined small-molecule inhibition accelerates developmental timing and converts human pluripotent stem cells into nociceptors. Nat Biotechnol 2012, 30(7): 715–720.

70. Ewels PA, Peltzer A, Fillinger S, Patel H, Alneberg J, Wilm A, et al. The nf-core framework for community-curated bioinformatics pipelines. Nat Biotechnol 2020, 38(3): 276–278.

71. Patro R, Duggal G, Love MI, Irizarry RA, Kingsford C. Salmon provides fast and bias-aware quantification of transcript expression. Nat Methods 2017, 14(4): 417–419.

72. Love MI, Huber W, Anders S. Moderated estimation of fold change and dispersion for RNA-seq data with DESeq2. Genome Biol 2014, 15(12): 550.

